# Bayesian calibration of process-based model PREBAS using multi-source data

**DOI:** 10.64898/2026.12.08.772180

**Authors:** Ritika Srinet, Annikki Mäkelä, Xianglin Tian, Mika Aurela, Mika Korkiakoski, Harri Mäkinen, Daesung Lee, Jari Hynynen, Mikko Peltoniemi, Francesco Minunno

## Abstract

Process-based models simulate forest carbon and structural dynamics based on physiological and ecological processes, but their reliability depends on accurate parameterization. Bayesian calibration has emerged as a robust approach to integrate prior knowledge with observational data, improving parameter estimation and uncertainty quantification. This study applied Bayesian calibration to two versions of the PREBAS model, a coupled canopy photosynthesis (PRELES) and tree growth model (CROBAS), using a comprehensive, multi-source dataset from 912 forest sites across Finland. This dataset combined multi-temporal forest structural observations from permanent growth and yield experiments, national forest inventory, old-growth forest stands, and daily fluxes from eddy covariance (EC) towers. In the new version of PREBAS model (PREBAS V2.0), below-ground carbon allocation and stand structural dynamics are linked to the organic layer carbon-to-nitrogen ratio (C:N ratio), replacing the fixed site type assumptions in the current version of PREBAS (PREBAS V1.0). The calibration of model parameters was carried out for three species, Scots pine (*Pinus sylvestris*), Norway spruce (*Picea abies*), and silver birch (*Betula pendula*), effectively reducing parameter uncertainty across both model versions. Posterior analysis revealed larger shifts in CROBAS parameters than in PRELES, consistent with greater improvements in simulated structural variables compared to fluxes. To test the general applicability and model performance across the country, both versions of the model were simulated at seven sites across a south-north transect and regional simulations across 19 administrative regions of Finland. The results highlighted the differences arising from the modifications in the model structure. PREBAS V2.0 more accurately captured productivity gradients and site-type effects, particularly in northern and low-fertility regions. Our results reflected that the calibrated PREBAS model was able to provide robust projections of forest carbon and structural dynamics across Finland, making it a reliable tool for analysing and forecasting forest dynamics across boreal forests.

## 1. Introduction

The accurate prediction of forest dynamics and carbon balance is crucial for understanding and mitigating the impacts of climate change. Process-based models simulate various ecosystem processes, including carbon fluxes, based on plant physiological and ecological mechanisms (Landsberg, 2003; C. Reyer, 2015). By incorporating detailed representations of plant physiology, soil processes, and climate interactions, these models provide valuable insights into forest growth and response to environmental changes and management practices. Given the increasing demand for forest projections at regional and national scales, these models are extensively being used for quantification of forest carbon and water fluxes and stand dynamics to understand their role in the global carbon cycle, and to assess the possible future changes associated with a changing climate (Mahnken et al., 2022). However, the simulations from these models require information on physiological, structural, and functional traits for model parameterization (Fontes et al., 2010; Landsberg, 2003).

Measurements of various physiological processes are often used to parameterize process-based models (Battaglia et al., 2004; Gonzalez-Benecke et al., 2014; Pietsch et al., 2005). The data needed to directly estimate the parameter values for these complex models is not often available. Uncertainties in parameter estimates significantly impact the accuracy of model outputs (van Oijen, 2017). Therefore, calibrating the process-based model parameters is essential to ensure that model outputs match measurements. The growing availability of long-term forest data from national forest inventories, permanent forest sample plots, eddy covariance (EC) sites, and other sources provides an opportunity for model evaluation and improving model accuracy (Hartig et al., 2012; van Oijen et al., 2013). Model-data fusion techniques serve as a link between the process-based models and empirical observations (Van Oijen et al., 2005).

Among these techniques, Bayesian calibration has gained increasing attention as a robust statistical approach for data assimilation (Forrester et al., 2021; Lonsdale et al., 2015; Raj et al., 2016; Van Oijen et al., 2005). Bayesian methods integrate prior knowledge with observational data, thereby improving parameter estimation and reducing uncertainties (Cameron et al., 2018; Reyer et al., 2016). The parameter estimation involves adjusting model parameters by comparing model outputs with observed data, thereby constraining process parameters through observational data (Hartig et al., 2012; Van Oijen et al., 2005). The Bayesian approach enables a probabilistic representation of model parameters, leading to improved uncertainty quantification (van Oijen, 2017). This approach has been used to enhance site-specific parameter estimation in process-based models by incorporating local variability for a more robust representation of forest dynamics (Fer et al., 2021). Some models, like 3-PG, a process-based model, have been calibrated to refine the model’s ability to predict forest growth under varying environmental conditions (Forrester et al., 2021).

While this calibration approach enhances model reliability, it also introduces a dependence on the data, ensuring that model predictions are more accurate, particularly under conditions resembling the calibration dataset (Minunno et al., 2019). Consequently, the quality and comprehensiveness of the dataset play a critical role in determining the robustness and general applicability of the model. The incorporation of data from diverse sources that encompass diverse environmental conditions, management, and processes enhances the effectiveness of the calibration, leading to more reliable predictions of forest structure and processes.

PREBAS is an open-access process-based model that is suitable for projecting the effects of different climatic conditions and harvest scenarios starting from real forest structure data at the landscape level. It combines the PRELES model (Mäkelä et al., 2008; Peltoniemi et al., 2015) to estimate forest carbon acquisition through photosynthesis (as gross primary productivity, GPP) and the CROBAS model (Mäkelä, 1997; Valentine & Mäkelä, 2005) to allocate GPP to respiration and component growth. PREBAS model has been extensively used to study forest and stand dynamics in the boreal region, which has led to new developments in the model (Junttila et al., 2023; Mäkelä et al., 2023). In the original version (PREBAS Version 1, denoted as PREBAS V1.0), nutrient availability and hence below-ground allocation is assumed to depend on site type (Minunno et al., 2019) and the carrying capacity is determined by the self-thinning law as quantified by Reineke (1933). The new version of PREBAS (PREBAS Version 2, denoted as PREBAS V2.0) includes two major enhancements, a refined below-ground carbon allocation framework following Mäkelä et al. (2022) and the carrying capacity is now dependent on the site fertility, quantified via the organic layer carbon-to-nitrogen ratio (C:N ratio). The updated fine root-to-foliage ratio (αr) and fungal proportion are modeled as functions of C:N, influencing below-ground carbon costs and priming effects on decomposition. Additionally, the Reineke parameter (k_Rein) and crown rise sensitivity (c_R) are parameterized as linear functions of C:N, enabling site-specific adjustments to stand structure and shading dynamics. In previous independent calibrations, PRELES module was calibrated using GPP and evapotranspiration (ET) data from EC sites over Finland and Sweden (Minunno et al., 2016), whereas CROBAS was calibrated using permanent growth and yield experiments and NFI data in Finland (Minunno et al., 2019).

The objective of this study is to calibrate the coupled PREBAS model using the Bayesian method and an extensive dataset from 912 sites across Finland, comprising data from permanent growth and yield experiments (PGE), national forest inventory (NFI), data from old-growth forest sites, and EC sites. It also aims to compare two versions of PREBAS model and analyze the model performance at the regional scale.

## 2. Materials and methods

### 2.1. PREBAS Model

PREBAS is a process-based model designed to project forest growth, carbon dynamics, and the impacts of climate and management based on inputs on daily weather, forest initial state, and management scenarios. It integrates two primary sub-models: PRELES, which estimates GPP and evapotranspiration, and CROBAS, which allocates the assimilated carbon to respiration and growth of different tree components.

In PRELES (Kalliokoski et al., 2018; Minunno et al., 2016; Peltoniemi et al., 2015), daily photosynthesis is calculated using a light-use-efficiency approach (Mäkelä et al., 2008), influenced by daily environmental inputs such as radiation, temperature, vapor pressure deficit, precipitation, and ambient CO₂ concentration. The interactions between the GPP, ET, and soil water content are simulated through simplified process-based relationships. ET is calculated through an empirical equation that accounts for GPP, vapor pressure deficit, and incoming radiation. The hydrological balance in the model is represented by a single-compartment soil water pool, a separate snowpack component, and a surface water interception pool.

In CROBAS (Minunno et al., 2019; Valentine & Mäkelä, 2005), tree growth is based on the acquisition and allocation of carbon and is equal to the annual net photosynthetic production. The annual photosynthetic rate is dependent upon the climatic factors and local interactions. The GPP is calculated as a product of foliage mass and mass-specific annual photosynthetic rate, which in PREBAS is derived from the GPP calculated by PRELES. Respiration is divided into two components: growth and maintenance. The annual growth is allocated to various biomass components - foliage, fine roots, and three sapwood fractions including stems, branches and coarse roots. The allocation of carbon between wood and foliage is based on the pipe model with dynamic crown rise, whereas the allocation between fine roots and foliage assumes that the fine root-to-foliage ratio depends on nutrient availability. CROBAS also accounts for species interaction for light competition. The stand density affects the light availability to trees and hence the foliage-specific photosynthesis and crown rise. It also affects tree mortality.

PREBAS V2.0 is a further development of PREBAS V1.0, incorporating two major changes, (i) dividing below-ground allocation and carbon use into fine root and fungal components, following Mäkelä et al. (2022), and (ii) making the carrying capacity, quantified as maximum stocking density, dependent on site fertility. In V2.0, the mass of fine roots consists of tree roots *(W_r_)*, root tips colonized by ectomycorrhizal fungi *(M)*, and the extramatrical hyphae of the fungi *(H)*. The part included in the colonized tips is generally embedded in fine root measurements, so the parameter *α_r_*, indicating the ratio of fine roots to foliage (*W_f_*), is defined as *W_f_ /(W_r_+M)* in V2.0 and is determined as an increasing function of the organic layer C:N ratio. Furthermore, the proportion of the fungal component in total fine-root-fungal mass increases with increasing organic layer C:N ratio following a logistic function. The fungal biomass has higher maintenance respiration and turnover rate than fine roots, implying that the carbon cost of below-ground structures increases with increasing fungal ratio and thus with organic layer C:N ratio. The model also includes a priming parameter, accelerating organic matter decomposition at sites with a stronger fungal component. As shown by Mäkelä et al. (2022), this model predicts that carbon use efficiency declines with latitude, and soil respiration somewhat increases at the same time. Due to a lack of data, we did not include the parameters of the fungal model in the calibration, but used the values estimated by Mäkelä et al. (2022).

The new carrying capacity model of version V2.0 is inspired by previous optimality approaches, suggesting that maximum foliage mass and hence stocking density depend on site fertility (Dewar, 1996; Franklin, 2007; Valentine & Mäkelä, 2012). We therefore adjust the Reineke parameter *k_Rein_* defined as the stand density at which mortality begins, which represents the maximum stand density standardized to a reference mean diameter at breast height of 25 cm (Pretzsch, 2006), as follows:

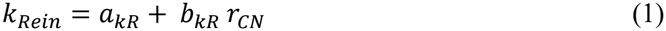

where *r_CN_* is the organic layer C:N ratio and *a_kR_* and *b_kR_* are parameters.

Variation in the maximum density leads to related variation in foliage mass and hence shading in the stand. Shading affects crown rise in PREBAS, but the effect of shading on crown rise may vary between site fertility classes, so we also introduce a dependence on the C:N ratio on the crown rise parameter *c_R_*∶

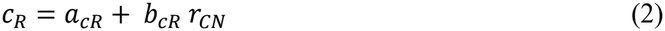

where *a_cR_* and *b_cR_* are parameters to be calibrated.

### 2.2. Data

PREBAS model was calibrated using an extensive multi-source dataset including multi-temporal forest stand structure data from permanent growth and yield experiments (PGE), national forest inventory (NFI) data, uneven-aged old-growth forests (OGF), and multi-site GPP and evapotranspiration data from EC sites across Finland (Figure 1, Table 1). The data on forest structural variables included height, diameter at breast height, basal area, height of crown base, volume, and age. The management data from these sites were used to define the thinnings. Multi-temporal data for these sites were assimilated into the model for model calibration.

**Figure 1.**
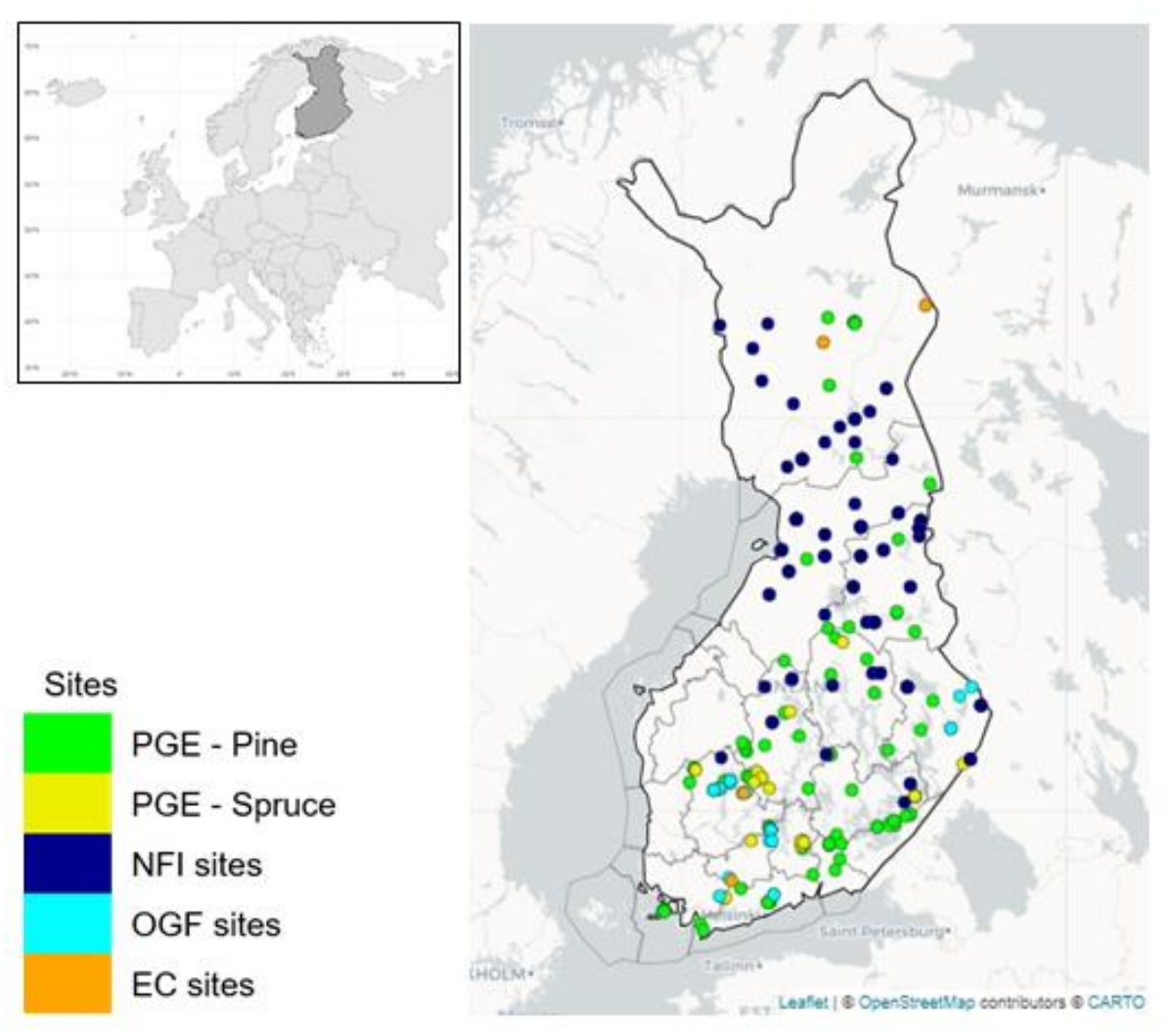
Locations of sites used in model calibration (PGE: permanent growth and yield experiment, NFI: national forest inventory, OGF: Old-growth forest, EC: Eddy covariance).

**Table 1.** Calibration dataset.

| **Data** | **Dataset** | **Number of plots** | **Species** | **Variables** | **Number of data points** |
|---|---|---|---|---|---|
| **PGE** | Permanent growth and yield experiments | 745 | Pine (n = 598), Spruce (n = 147) | H, D, B, Hc, V | 2637 |
| **NFI** | National Forest Inventory | 137 | Pine, Spruce, Birch | H, D, B, Hc | 223 |
| **OGF** | Old-growth forest | 26 | Pine, Spruce, Birch | H, D, B, Hc | 775 |
| **EC** | Eddy covariance sites | 4 | Pine, Spruce, Birch | H, D, B, Hc, GPP, ET | 102 for H, D, and B each; 10220 for daily GPP and ET, comprising 28 site years of EC flux data |

H: Height, D: Diameter at breast height, B: Basal area, Hc: Height of the crown base, GPP: gross primary productivity, ET: Evapotranspiration

#### 2.2.1. Permanent growth and yield experiment data

This dataset was sourced from the long-term growth and yield experiments established by the Finnish Forest Research Institute (now part of Natural Resources Institute Finland, Luke) to investigate the effects of thinning intensity on growth and yield of the stands. Treatments covered unthinned control plots and thinnings from below with intensities ranging from low intensity thinnings to about 45% removal of stand basal area. The data set consisted of 115 stands comprising 745 plots, with 598 plots dominated by Scots pine (*Pinus sylvestris*) and 147 plots dominated by Norway spruce (*Picea abies*). (Table1). The average area of the plots was 1000–1600 m^2^ (range 500–2500 m^2^).

The sites were classified into five site classes following the Finnish convention (Mäkelä et al., 2016) based on Cajander (1949). The soil organic layer C:N ratio that was used as soil fertility indicator was estimated from the site class and latitude based on an empirical relationship (Mäkelä et al. 2020). Stands were even-aged, pure or almost pure stands growing on mineral soil. The experimental plots were measured 2–9 times, the longest measurement period being 84 years. The data were collected between 1928 and 2014. In each plot, the tree species, social position in the stand and stem diameter were measured on all trees. Tree height and crown base height were measured on randomly selected sample trees (∼20 – 40 per plot) and modelled for the other trees on the basis of stem diameter. In addition, crown base heights were not measured in the earliest measurement of some experiments. Stem volumes of the sample trees were calculated using volume functions based on the measured stem diameters and tree height (Laasasenaho, 1982). The volume of the other trees was calculated using smoothing functions fitted to the sample tree data. Most of the experiments were established at the first thinning stage in young stands, but some experiments were also established in older stands. Stand age at the first measurement ranged from 12 to 116 yrs, stand density from 160 to 14360 ha^−1^. In the last measurement, stand age ranged from 37 to 143 yrs.

#### 2.2.2. National forest inventory data

The NFI dataset used in this study is sourced from previous studies (Härkönen et al., 2010; Minunno et al., 2019) where it had been used to provide information about the growth rate of the mean tree variables and calibration of PREBAS model. The data used was taken from two consecutive measurements, 1985 and 1995, from permanent plots of the Finnish NFI. It consists of 137 sample plots (Figure 1, Table 1), which is a subsample of the entire NFI dataset. It includes 223 species-plot subsets of Scots pine, Norway spruce, and silver birch (Betula pendula). About 33% of the NFI plots were mono-specific stands, in 41% of the plots, two of the three species were present, and the remaining 26% of the plots were mixed stands of pine, spruce, and birch.

The selection criteria for these sites are defined in more detail in Härkönen et al., 2010. The sample plots were located on mineral soil, and the site type was site type 2 (fertile and moist), 3 (medium fertility), 4 (lower fertility and moisture), or 5 (poor and dry) (Cajander, 1949). The data used in the study included the basal-area-weighted tree height (H, m), height of crown base (Hc, m), diameter at breast height (D, cm), and basal area (B, m^2^ ha^−1^). The diameter measurements had been taken on all trees, while height and crown base height (Hc, m) were measured on sample trees and modelled for the other trees based on the measured diameter.

#### 2.2.3. Old-growth Forest

The data on the old-growth forests include three consecutive measurements of 26 sites collected in southern and central Finland (LUMES dataset, Peltoniemi & Mäkipää, 2011). The study plots were established on the unmanaged stands which were considered nearly natural forests in between 1990 and 1999; and two repeated measurements were made in 2006–2007 and 2019. The stands were located in southern to central Finland. These sites represented the moist and fertile site types 2 and 3 (Cajander, 1949). Most plots were dominated by Norway spruce with varying mixtures of Scots pine, silver birch, and other broadleaf species. The data used in the study included the basal-area-weighted tree height (H, m), diameter at breast height (D, cm), height of crown base (Hc, m), and basal area (B, m^2^ ha^−1^). Diameter measurements were taken on all trees, while tree height and height of the crown base (Hc, m) were measured on sample trees and modelled for the other trees based on the measured diameter (Hu et al., 2023).

#### 2.2.4. Eddy covariance based GPP and ET

The EC sites included in the study were Hyytiälä, Lettosuo, Sodankylä, and Värriö (Table 2). The dataset includes gap-filled, daily averaged GPP, ET, and meteorological data from these sites. The EC sites provide 28 site years of data.

**Table 2.** Site characteristics of Eddy covariance sites.

| **S. No.** | **Site** | **Latitude** | **Longitude** | **Elevation** | **Site type** | **Ecosystem** | **Dominant species** |
|  |  | **(deg)** | **(deg)** | **(m)** |  |  |  |
|---|---|---|---|---|---|---|---|
| 1 | Hyytiälä | 61.84741 | 24.29477 | 180 | Site type 4 (mesic) | Evergreen Needleleaf Forests | Scots pine |
| 2 | Lettosuo | 60.64183 | 23.95952 | 111 | Site type 2 (herb-rich peatland) | Nutrient-rich peatland forest | Scots pine, with Norway spruce, and birch<br>After harvest (2016): Norway spruce and birch |
| 3 | Sodankylä | 67.36239 | 26.63859 | 179 | Site type 5 (sub-xeric) | Evergreen Needleleaf Forest | Scots pine |
| 4 | Värriö | 67.7549 | 29.61 | 395 | Site type 5 (sub-xeric) | Evergreen Needleleaf Forest | Scots pine |
| **S. No.** | **Site** | **Age** | **Years of flux data measurements included in the study** | **Ndata GPP** | **Ndata ET** | **Reference** |  |
| 1 | Hyytiälä | 60 years | 2008–2019 | 4380 | 4380 | Mammarella et al., 2026 |  |
| 2 | Lettosuo | 55 years | 2010–2020 | 4015 | 4015 | Korkiakoski et al., 2026 |  |
| 3 | Sodankylä | 60-100 years old | 2019–2020 | 730 | 730 | FMI Sodankylä station |  |
| 4 | Värriö | 65-70 years old (in 2017) with a few older trees (up to 150 years) | 2016–2018 | 1095 | 1095 | Kolari et al., 2026 |  |

#### 2.2.5. Weather data

PREBAS required daily weather inputs of mean air temperature (T, °C), precipitation (R, mm day^−1^), photosynthetic photon flux density (PPFD, μmol m^−2^ day^−1^), and vapour pressure deficit (VPD, kPa). The daily weather input was prepared from the Finnish Meteorological Institute (FMI) 1 km × 1 km gridded meteorological dataset (Aalto et al., 2016; Pirinen et al., 2022) available for the period from 1961 to 2022. This dataset has been prepared using the daily observational data from weather stations across Finland, which has been interpolated into a 1km × 1km grid using kriging (kriging with external drift, KED) with external predictors, like elevation, as covariates. The data for daily mean temperature and daily precipitation sum were available directly, PPFD was calculated using the global radiation, and VPD was calculated using the daily mean temperature and relative humidity data from FMI gridded meteorological dataset. For each plot, data from the closest grid point was used as the weather input. As the data covered years from 1961 to 2022, for the selected sites with forest measurements available before 1961, randomly sampled weather data from 1961 to 2022 was used. The model also requires daily atmospheric CO_2_ concentration (ppm) as an input. The daily CO_2_ concentration at Mauna Loa (Pétron et al., 2026), sourced from NOAA, was used as the daily CO2 input. For the EC sites, the daily observed meteorological data from EC towers were used as the weather input.

### 2.3. Bayesian calibration of PREBAS model

Bayesian framework was applied to constrain the parameters of the two PREBAS versions, combining prior parameter distributions with observed data to obtain posterior distributions. The Bayesian framework (van Oijen et al., 2011), consisting of three steps - Bayesian calibration, Bayesian model comparison, and analysis of model–data mismatch - was used to analyze the model behavior.

#### 2.3.1. Model calibration

For PRELES, the most influential parameters (Table 3a) outlined by Peltoniemi et al. (2015) were calibrated. The CROBAS parameters included in the calibration are shown in Table 3b. Bayesian calibration of model parameters was carried out for three species, Scots pine, Norway spruce, and silver birch (Figure 2).

**Figure 2.**
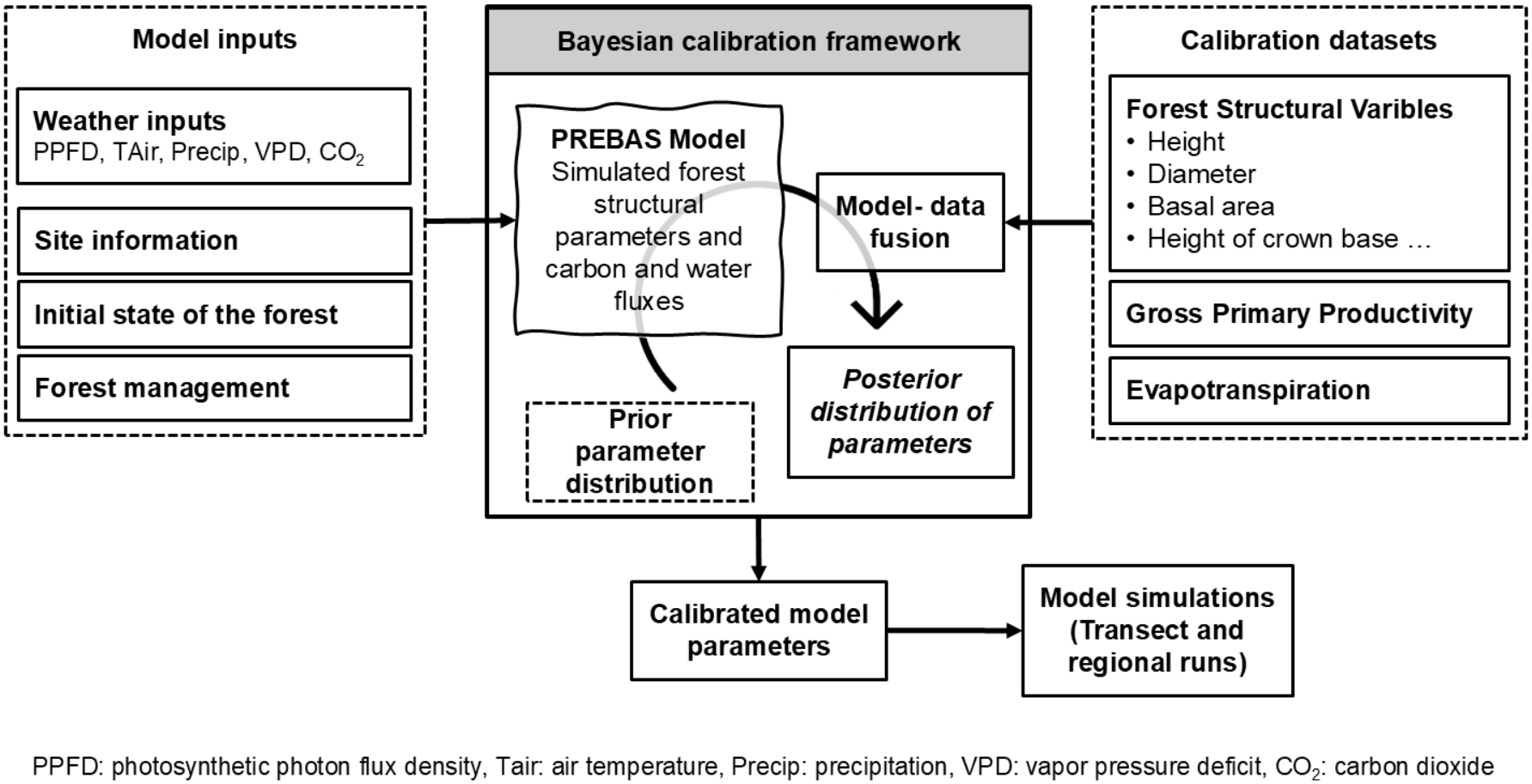
Outline of the PREBAS calibration workflow

**Table 3a.** PRELES parameters included in calibration.

| **Parameter** | **Symbol** | **Start value** | **Range** |  |
|  |  |  | **Minimum** | **Maximum** |
|---|---|---|---|---|
| Potential light use efficiency | *β* | 0.748018 | 0.5 | 1 |
| Delay parameter for ambient temperature response | *τ* | 13.23383 | 7 | 15 |
| Threshold for state of acclimation change | *X<sub>0</sub>* | -3.96579 | -10 | 15 |
| Acclimation state maximum | *S<sub>max</sub>* | 18.76696 | 15 | 20 |
| Sensitivity parameter for VPD response | *κ* | -0.13047 | -1 | -0.05 |
| Light modifier parameter | *γ* | 0.034459 | 0.000103 | 0.503 |
| Threshold for linear decrease of f<sub>WP</sub> - Soil water modifier for evaporation soil water modifier for gross primary production | *ρ<sub>P</sub>* | 0.450828 | 0 | 0.999 |
| Transpiration parameters | *α* | 0.324463 | 0.000001 | 10 |
| Parameter adjusting water use efficiency with VPD | *λ* | 0.874151 | 0.0001 | 1 |
| Evaporation parameter | *χ* | 0.075601 | 0 | 2.5 |
| Threshold for linear decrease of f<sub>WE</sub> - Soil water modifier for evaporation | *ρ<sub>E</sub>* | 0.541605 | 0.4 | 0.9999 |
| Parameter adjusting water use efficiency if soil water is limiting GPP (f<sub>WP</sub>) | *ν* | 0.273584 | 0.0001 | 2.5 |
| Maximum canopy water | *Cw<sub>max</sub>* | 4.970496 | 0.5 | 10 |

**Table 3b.** CROBAS parameters included in calibration. The letters in parentheses next to the values indicate the tree species to which each value applies: (p) = pine, (s) = spruce, and (b) = birch.

| **Parameter** | **Symbol** | **Start value** | **Range** |  | **Version** | **Reference** |
|  |  |  | **Minimum** | **Maximum** |  |  |
|---|---|---|---|---|---|---|
| Light level at crown base that prompts full crown rise (to follow height growth) | *cR* | 0.224060068(p),<br>0.1(s),<br>0.152773(b) | 0.15(p),<br>0.075(s),<br>0.15(b) | 0.25(p), 0.225(s), 0.2(b) | all | Expert assessment |
| Wood density (kgC m<sup>-3</sup>) | *ρ<sub>w</sub>* | 195.1657175(p),<br>175(s),<br>250(b) | 190(p),<br>170(s),<br>200(b) | 210(p), 220(s), 300(b) | all | Kärkkäinen, 2007 |
| Specific leaf area (m2/kg C) (all-sided) | *S<sub>la</sub>* | 20.00788979(p),<br>20.02536(s),<br>40.06698(b) | 20(p),<br>20(s),<br>35(b) | 30(p), 35(s), 50(b) | all | Ilomäki et al., 2003; Kantola & Mäkelä, 2006; Oker-Blom, 1985 |
| Homogeneous extinction coefficient (all-sided) | *k<sub>H</sub>* | 0.250032395(p),<br>0.2503559(s),<br>0.3159287(b) | 0.25(p),<br>0.25(s),<br>0.15(b) | 0.32(p), 0.32(s), 0.32(b) | all | Duursma et al., 2010 |
| Leaf longevity (yr) | *v<sub>F</sub>* | 3.907395829(p),<br>9.728822(s),<br>1(b) | 2.5(p),<br>7(s),<br>0.8(b) | 4(p), 10(s), 1.2(b) | all | (Ťupek et al., 2015) |
| Fine root longevity (yr) | *v<sub>R</sub>* | 0.907779899(p),<br>1.2(s),<br>0.997538(b) | 0.5(p),<br>0.6(s),<br>0.5(b) | 1.5(p), 2.5(s), 1.5(b) | all | (Leppälammi-Kujansuu et al., 2014) |
| Growth respiration rate (kg C / kg C / yr) | *c* | 0.299903561(p),<br>0.2694873(s),<br>0.320922(b) | 0.2(p),<br>0.2(s),<br>0.2(b) | 0.3(p), 0.3(s), 0.4(b) | all | Expert assessment |
| Maintenance respiration rate of foliage | *m<sub>F</sub>* | 0.200662717(p),<br>0.4(s),<br>0.304339(b) | 0.2(p),<br>0.3(s),<br>0.2(b) | 0.5(p), 0.5(s), 0.5(b) | all | Ryan, 1995, 2013 |
| Maintenance respiration rate of fine roots | *m<sub>R</sub>* | 0.230958309(p),<br>0.2(s),<br>0.23637(b) | 0.2(p),<br>0.2(s),<br>0.2(b) | 0.4(p), 0.4(s), 0.4(b) | all |  |
| Maintenance respiration rate of wood | *m<sub>W</sub>* | 0.030021719(p),<br>0.03005746(s),<br>0.012763(b) | 0.03(p),<br>0.01(s),<br>0.01(b) | 0.05(p), 0.05(s), 0.05(b) | all |  |
| Ratio of coarse root biomass to above-ground sapwood biomass | *β<sub>0</sub>* | 0.286901799(p),<br>0.2(s),<br>0.5(b) | 0.25(p),<br>0.15(s),<br>0.4(b) | 0.35(p), 0.35(s), 0.6(b) | all | Valentine & Mäkelä, 2005 |
| Ratio of mean branch pipe length to crown length | *β<sub>B</sub>* | 0.399765728(p),<br>0.4(s),<br>0.4(b) | 0.2(p),<br>0.2(s),<br>0.35(b) | 0.4(p), 0.5(s), 0.6(b) | all |  |
| Ratio of mean pipe length in stem above crown base to crown length | *βs* | 0.380067297(p),<br>0.6(s),<br>0.214842(b) | 0.2(p),<br>0.2(s),<br>0.2(b) | 0.5(p), 0.8(s), 0.5(b) | all |  |
| Stand density at which mortality begins when diameter is 25 cm | *k<sub>Rein</sub>* | 855.0095222(p),<br>1037.631(s),<br>1064.4626(b) | 350(p),<br>350(s),<br>350(b) | 1200(p), 1200(s), 1200(b) | V1.0 | Pretzsch, 2006 |
| Adjusting photosynthesis rate of per weight of foliage biomass | *s<sub>0scale</sub>* | 0.975595581(p),<br>0.3(s),<br>0.6(b) | 0.4(p),<br>0.1(s),<br>0.4(b) | 1(p), 1(s), 1(b) | all |  |
| Ratio of fine roots to foliage mass for site type 1 | *α<sub>R</sub>* | 0.4(p),<br>0.1(s),<br>0.35(b) | 0.32(p),<br>0.08(s),<br>0.28(b) | 0.48(p), 0.12(s), 0.42(b) | V1.0 | Helmisaari et al., 2007 |
| Ratio of fine roots to foliage mass for site type 2 | *α<sub>R</sub>* | 0.44(p),<br>0.28(s),<br>0.5(b) | 0.352(p),<br>0.21(s),<br>0.4(b) | 0.528(p), 0.336(s), 0.6(b) | V1.0 |  |
| Ratio of fine roots to foliage mass for site type 3 | *α<sub>R</sub>* | 0.47(p),<br>0.38(s),<br>0.64(b) | 0.3525(p),<br>0.266(s),<br>0.512(b) | 0.564(p), 0.456(s), 0.768(b) | V1.0 |  |
| Ratio of fine roots to foliage mass for site type 4 | *α<sub>R</sub>* | 0.64(p),<br>0.48(s),<br>0.75(b) | 0.448(p),<br>0.312(s),<br>0.6(b) | 0.768(p), 0.576(s), 0.9(b) | V1.0 |  |
| Ratio of fine roots to foliage mass for site type 5 | *α<sub>R</sub>* | 0.84(p),<br>0.58(s),<br>0.94(b) | 0.588(p),<br>0.348(s),<br>0.752(b) | 1.008(p), 0.696(s), 1.128(b) | V1.0 |  |
| intercept of k<sub>Rein</sub> function (eqn. 1) | *a*<sub>kR</sub> | 1200(p),<br>1300(s),<br>1200(b) | 500(p),<br>500(s),<br>500(b) | 2500(p), 3000(s), 2500(b) | V2.0 | Expert assessment |
| slope of k<sub>Rein</sub> function (eqn. 1) | *b*<sub>kR</sub> | -15(p),<br>-15(s),<br>-15(b) | -25(p),<br>-40(s),<br>-25(b) | -5(p), -5(s), -5(b) | V2.0 | Expert assessment |
| intercept of cR function (eqn. 2) | *a*<sub>cR</sub> | 0(p),<br>0(s),<br>0(b) | -0.1(p),<br>-0.1(s),<br>-0.1(b) | 0.1(p), 0.1(s), 0.1(b) | V2.0 | Expert assessment |
| slope of cR function (eqn. 2) | *b*<sub>cR</sub> | 0.01(p),<br>0.003(s),<br>0.01(b) | 0(p),<br>0(s),<br>0(b) | 0.1(p), 0.1(s), 0.1(b) | V2.0 | Expert assessment |

The model inputs, categorized as weather inputs, site information, forest initial state, and management, were prepared. The Bayesian calibration framework requires definitions of prior parameter distributions (Van Oijen et al., 2005). We used priors based on previous calibrations of PRELES (Minunno et al., 2016) and CROBAS (Minunno et al., 2019), delimited by the minimum and maximum values of the parameters. The prior ranges were determined based on expert knowledge and evidence from the literature. For CROBAS parameters, the ranges varied by species. The variables used for model calibration were basal area (B), diameter at breast height (D), tree height (H), height of the crown base (Hc), stand volume (V), daily GPP, and ET. The data were assumed to be normally distributed. To account for the uncertainty in the data, it was assumed that the data uncertainty is linearly related to the magnitude of predictions

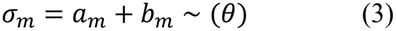

where *σ_m_* is the standard deviation. The coefficients *a_m_* and *b_m_* were included in the calibration and were assumed to vary for each data type.

In the Bayesian framework, the likelihood functions are used to update the prior distribution of the parameters. We used likelihood functions proposed by Sivia et al. (2006) as they are heavy-tailed and put less weight on the outliers (Sivia, 2006; van Oijen et al., 2011). The posterior distribution was numerically sampled using the Differential Evolution Markov Chain Monte-Carlo (MCMC) algorithm (DEzs MCMC) (ter Braak & Vrugt, 2008). The MCMC method (Metropolis et al., 1953) aims to converge the sampling on the region of the parameter space with the highest probability density (Van Oijen et al., 2005). The Bayesian calibration was carried out iteratively, and all the chains were joined after discarding the burn-in and were considered as a unique sample from the target distribution. DEzs MCMC runs were made with three internal chains, which were used to evaluate convergence. The Gelman-Rubin diagnostic (Gelman & Rubin, 1992) was used to test the parameter convergence. The convergence was accepted when the multivariate potential scale reduction factor was ≤ 1.1 (Gelman et al., 2003). The PREBAS model V1.0 and V2.0 were calibrated using the same method and database.

#### 2.3.2. Model comparison

Bayesian model comparison allows the evaluation of different model structures on the basis of their relative likelihoods (Minunno et al., 2013; van Oijen et al., 2011). In this case, the probability distribution to be informed by the data is for the model selection (Kass & Raftery, 1995). The integrated likelihood, also known as the marginal likelihood, is calculated as the integral of the likelihood function over the space spanned by the prior parameter distribution of each model (Minunno et al., 2013; van Oijen et al., 2011). A higher marginal likelihood indicates a more plausible model.

#### 2.3.3. Analysis of model-data mismatch

The coefficient of determination (r^2^) and root mean squared error (RMSE) were calculated for the variables used in the model calibration (H, D, B, Hc, V, GPP, and ET) from the observed and simulated values from three model cases (1) PREBAS V1.0 of the model with prior parameters definitions, (2) PREBAS V1.0 of the model with calibrated parameters, and (3) PREBAS V2.0 the model with calibrated parameters. For these model cases, the mean squared error (MSE) was also calculated. The MSE was decomposed into three components (Kobayashi & Salam, 2000):

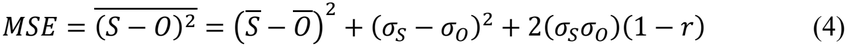

where *S* is the simulated values from the model and *O* is the observed data, *σ_S_* and *σ_O_* are their respective standard deviations, and *r* is the correlation between simulated and observed data. The first component of MSE is a measure of the average deviation of the simulations from the data (i.e., bias error), the second element indicates whether the variability in the data was well-captured by the simulations (i.e., variance error) and the third element expresses the ability of the model to reproduce the pattern of the fluctuations among the data (i.e., phase shift error or correlation error) (Kobayashi and Salam, 2000).

#### 2.3.4. Uncertainty analysis

Predictive uncertainty was quantified from 1000 posterior parameter samples drawn from the Bayesian calibration, applied to PREBAS V1.0 with calibrated parameters and PREBAS V2.0 with calibrated parameters. For each observation, the 95% posterior predictive interval (PI) was defined by the 2.5th and 97.5th percentiles of the simulation ensemble. The total PI was calculated by incorporating the PI widths and the observational error models (equation 5, Dietze, 2017) by sampling:

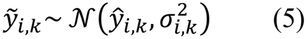

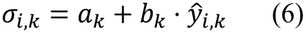

where ŷ*_i_*_,*k*_ is the simulated value for the posterior sample *k*, and *a_k_*, *b_k_*are the corresponding posterior error coefficients for each variable for the posterior sample *k*. The calibration robustness was assessed using the coverage probability, that is, the proportion of observations falling within the 95% PI <u>(Gelman</u> <u>et al., 2013)</u>. The coverage was computed globally for the five structural variables and fluxes (H, D, B, Hc, V, GPP, and ET).

### 2.4. Model testing

To test the model’s performance and generality across Finland, two different approaches were used to simulate both model versions. This involved (1) Transect runs - model simulations at seven selected locations across a North-South transect, with five site types (fertility classes) initialized for pine- and spruce-planted forests from seedling state, and (2) Regional runs – regional simulations across 19 administrative regions in Finland, initialized using multisource NFI (MS-NFI) data (Mäkisara et al., 2019).

The transect runs, carried out using the calibrated parameters for each model version, were used to analyze the trends of stand growth and their variation with site fertility and latitude. These simulations were carried out with and without management for pine and spruce for 100 years at each of the transect sites. The simulations with default management included thinnings and clearcuts, which occurred when the mean diameter reached the recommended levels of thinning. The soil carbon pools were initialized by running the model for 100 years to generate the default initial soil carbon pools based on site type. Using the outputs from this preliminary run, the steady-state soil carbon pools were calculated. These steady-state soil carbon pools were used to initialize the transect runs.

From these simulations, the mean annual increment (MAI, m^3^ ha^-1^ y^-1^), defined as the mean cumulative stemwood production per year, was also calculated for the rotation. The MAI from the models was compared to the MAI from the yield tables for pine and spruce. The yield tables are based on empirical models specific to Finnish forests, developed using forest growth data from southern Finland for spruce and from northern and southern Finland for pine (Vuokila & Väliaho, 1980). For the comparison with transect run sites, yield tables with similar conditions to the transect sites were selected. To understand the model behaviour and stand growth, another set of transect runs was also carried out with no management.

The regional runs were carried out following Junttila et al. (2023) and Mäkelä et al. (2023). Both versions of the model were initialized using MS-NFI data available in a 16 m × 16 m grid. The climatic inputs from the FMI 1 km × 1 km gridded meteorological dataset were used. The model was run from 2015 to 2024. The climate data was prepared by randomly sampling from this period. For the regional simulations, the segments consisting of homogeneous pixels were used as computational units. In each region, the simulations were performed for a random set of 20000 pixels sampled from the segmented data to generate a representative sample for the region. The simulations were carried out for all the regions using two model versions with their calibrated set of parameters. The aggregated regional outputs were compared with the regional forestry statistics for 2019 to 2023 from the Natural Resources Institute Finland, Luke (Luke, 2025).

## 3. Results

### 3.1. PREBAS calibration

#### 3.1.1. Parameter estimates and uncertainties

Both PREBAS V1.0 and V2.0 reached convergence, with a multivariate potential scale reduction factor ≤ 1.1, after which the posterior parameter distributions were analyzed. Using Bayesian calibration, we were able to reduce the parametric uncertainty of PREBAS. There were reductions in the width of the posterior distribution of PRELES parameters in comparison to the prior distribution.

The largest reduction in uncertainty was for transpiration parameter (α), evaporation parameter (χ), light modifier parameter (γ), threshold for state of acclimation change (X_0_), and parameters acclimation state maximum (S_max_), while the lowest reduction in uncertainty was for parameters threshold for linear decrease of soil water modifier for evaporation (ρ_E_), delay parameter for ambient temperature response (τ), maximum canopy water (Cw_max_), and parameter adjusting water use efficiency if soil water is limiting GPP (ν). This reduction in the uncertainty of the parameters was greater for PRELES parameters from V2.0 of the model than from V1.0 (figure 3), apart from for the parameters Smax, λ, χ, and ρ_E_. The main differences in the parameter values in the model versions were observed in the sensitivity parameter for VPD response (κ), transpiration parameters (α), and parameter adjusting water use efficiency if soil water is limiting GPP (ν).

**Figure 3.**
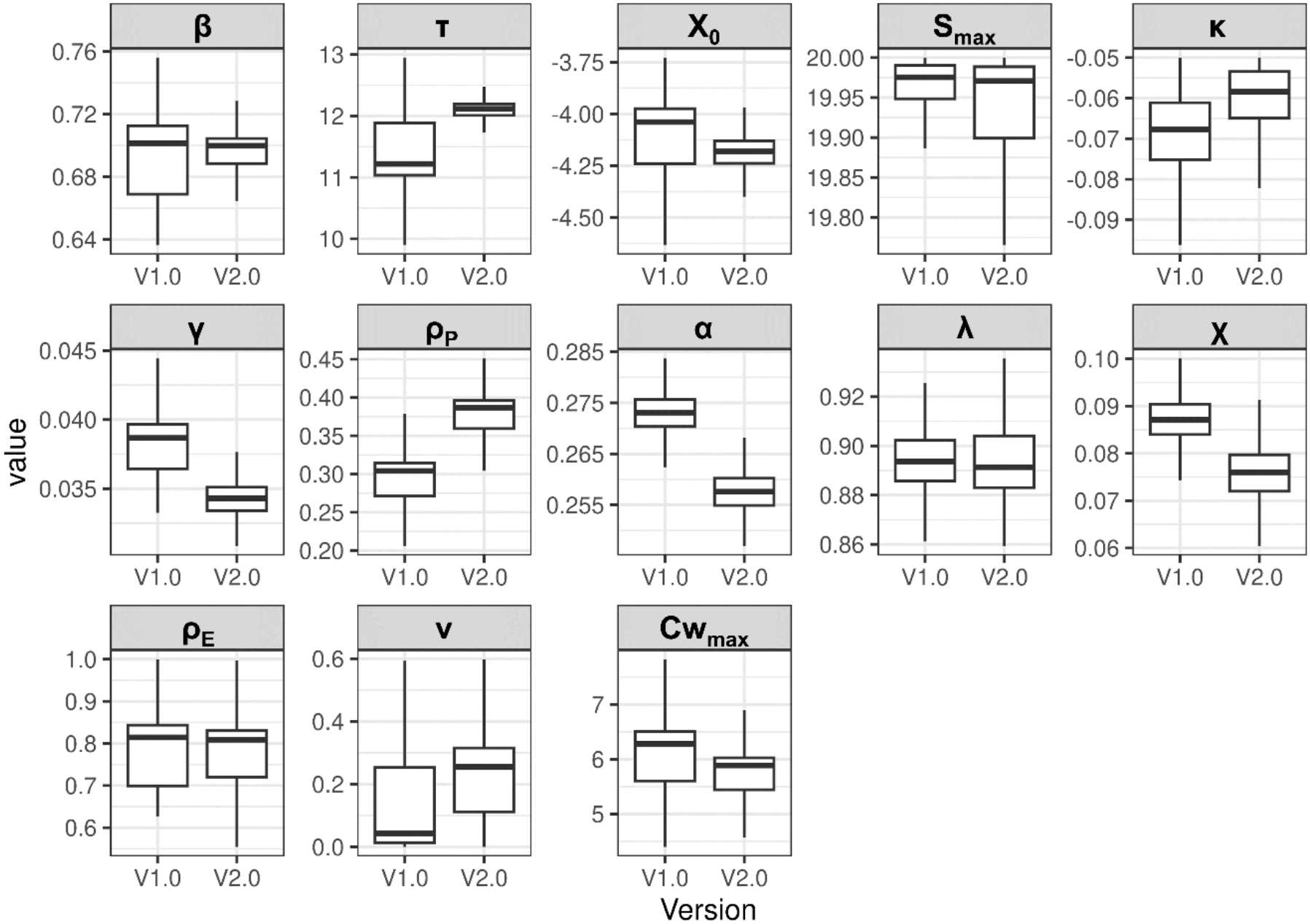
Marginal posterior distributions of PRELES parameters obtained from the calibration of V1.0 and V2.0.

The reduction in the width of the posterior distribution of CROBAS parameters was consistently observed in both versions of the model for pine and spruce (figure 4). The parameter values of birch were not as constrained for the light absorption parameter (light extinction coefficient, k), growth respiration rate (c), and respiration-related parameters (m_F_, m_R_, and m_W_). The main differences in the parameter values in the two versions of the model were observed in the wood densities (ρ_W_), light extinction coefficient (k), fine root longevity (v_R_), maintenance respirations (m_F_, m_R_, and m_W_), root biomass and crown length related parameters (β_0_, β_B_, and β_S_). The marginal posterior distributions, however, provide an incomplete characterisation of parameter uncertainty as they do not capture interactions between parameters (Minunno et al., 2019). The correlation analysis of the posterior parameters is presented in Section S2.

**Figure 4.**
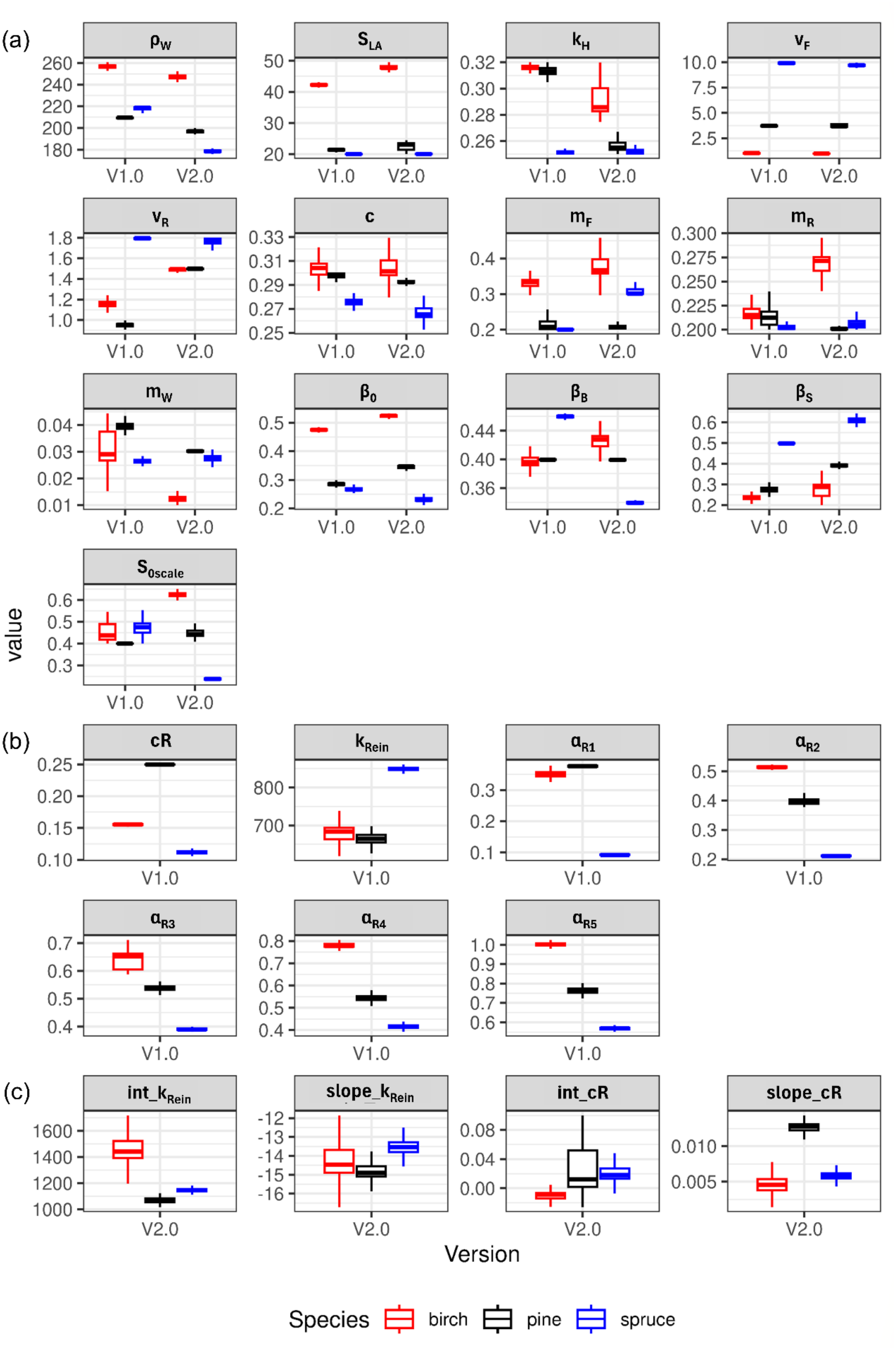
Marginal posterior distributions of CROBAS parameters obtained from the calibration of V1.0 and V2.0 for pine, spruce, and birch, (a) calibrated parameters from both model versions, (b) calibrated parameters from V1.0, and (c) calibrated parameters from V2.0.

The standard deviations were calculated from the error parameters included in the calibration for height, DBH, basal area, height of crown base, volume, GPP and ET (figure 5). For the structural variables (height, DBH, basal area, height of crown base, and volume), the slopes of the standard deviation calculated from the V1.0 were higher than that of V2.0 implying that the errors in the V1.0 increase more rapidly for the higher values of the variables. The slopes of standard deviations for GPP and ET were similar in both model versions.

**Figure 5.**
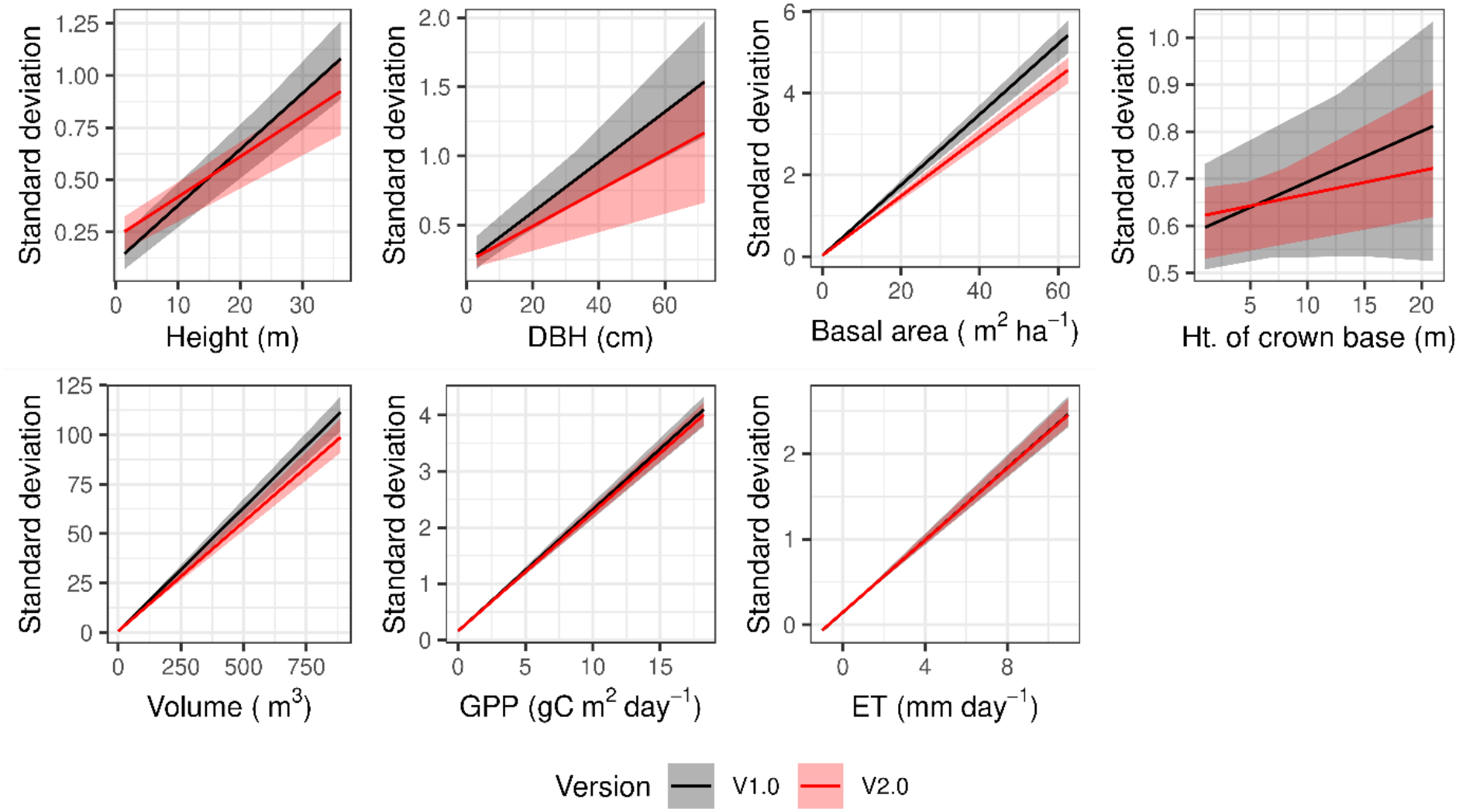
Error magnitudes calculated as a function of stand variables included in the calibration (eqn. 3).

#### 3.1.2. Model comparison

We employed Bayesian model comparison using the Bayes factor. The integrated likelihood value calculated from PREBAS V2.0 was found to be higher than that of PREBAS V1.0. This indicated the higher plausibility of V2.0.

#### 3.1.3. Model simulations using calibrated parameters

Both model versions were used to predict the forest structural variables and daily fluxes. The observed vs. simulated values for daily GPP showed similar R^2^ and RMSE values in both the model versions with prior and calibrated parameters (Figure 6). The model performed best at Hyytiälä, followed by Sodankylä, and Lettosuo. The model performances were found to be the worst at the northernmost EC site at Värriö. There were slight improvements in the R^2^ and RMSE values when comparing daily ET values from the observations and simulations (Figure 6).

**Figure 6.**
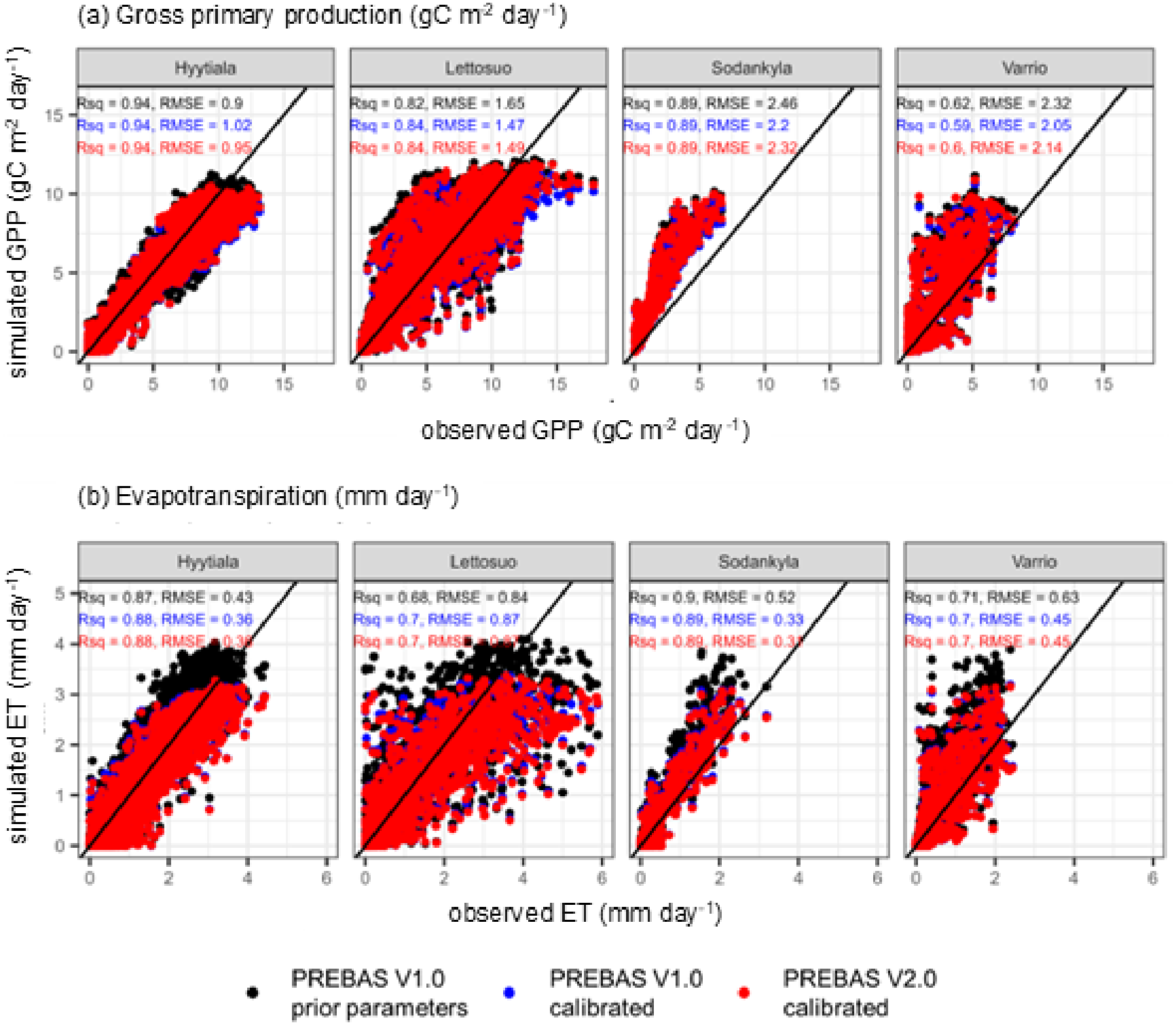
Observed vs. simulated daily fluxes for four eddy covariance flux sites.

The structural variables showed improvements in the R^2^ and RMSE values when using the calibrated parameters in both model versions (Figure 7). V1.0 with prior parameters showed overestimations in height, basal area, height of crown base, and volume. The calibration was able to overcome these overestimations. The predictions of H and DBH showed a good fit against the observed values from the calibration sites for all three species. The model versions showed comparable performances in predicting the forest structural variables at the calibration sites.

**Figure 7.**
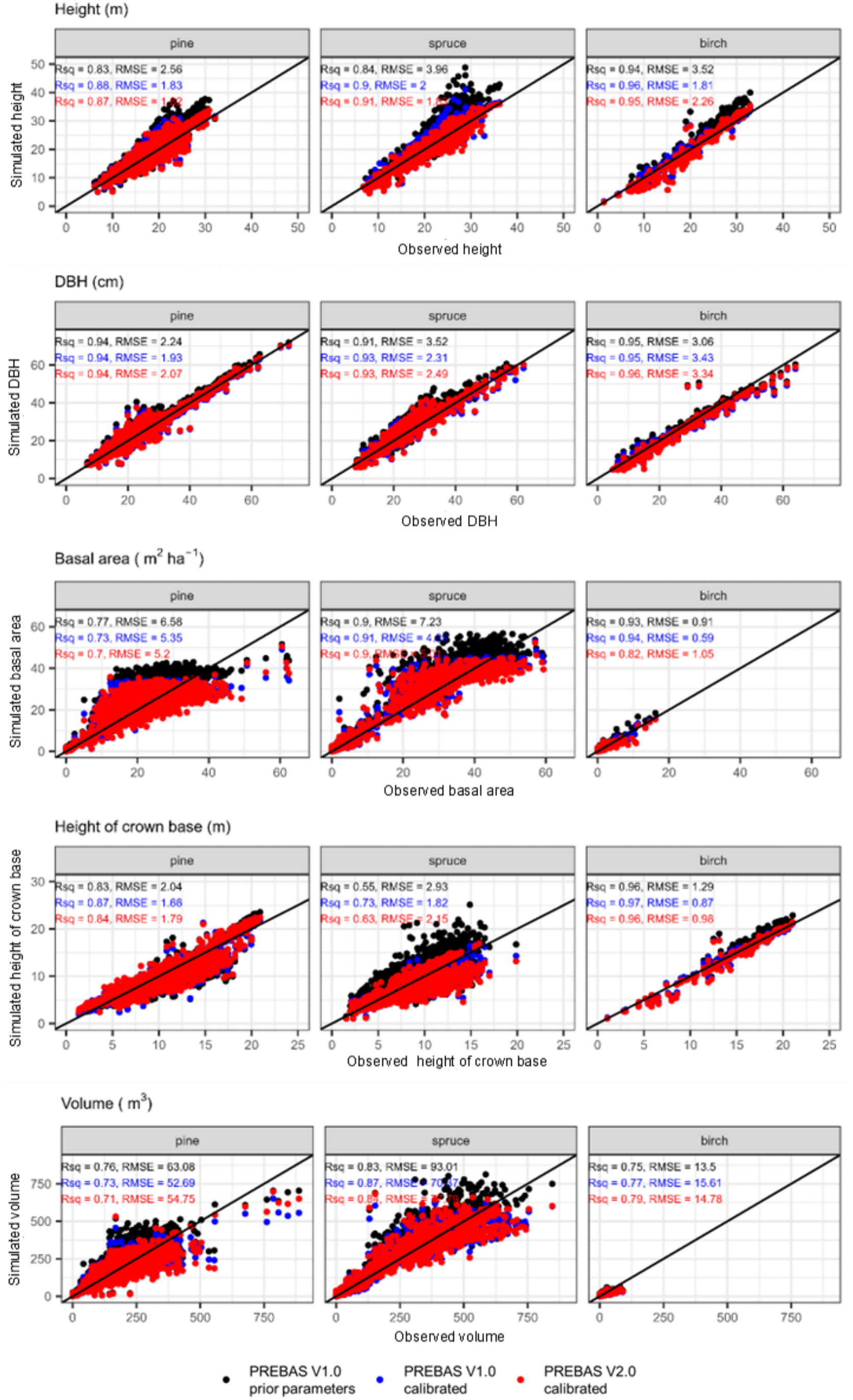
Observed vs. simulated structural variables for pine, spruce, and birch at calibration sites.

The calibration process resulted in the reduction of the overall MSE for all the structural variables (Figure 8). For the height predictions, all three components of MSE were found to have reduced strongly for pine, spruce, and birch (MSE =). For DBH, these components were strongly reduced for pine and spruce, whereas for birch, there was a reduction in the variance and correlation errors, but a slight increase in the bias error, especially in V2.0. For the basal area, the correlation error increased for pine, with an overall reduction in MSE for all three species. There were significant reductions in the bias and variance errors for height of the crown base and volume. For daily fluxes, there were small reductions in the correlation and bias errors.

**Figure 8.**
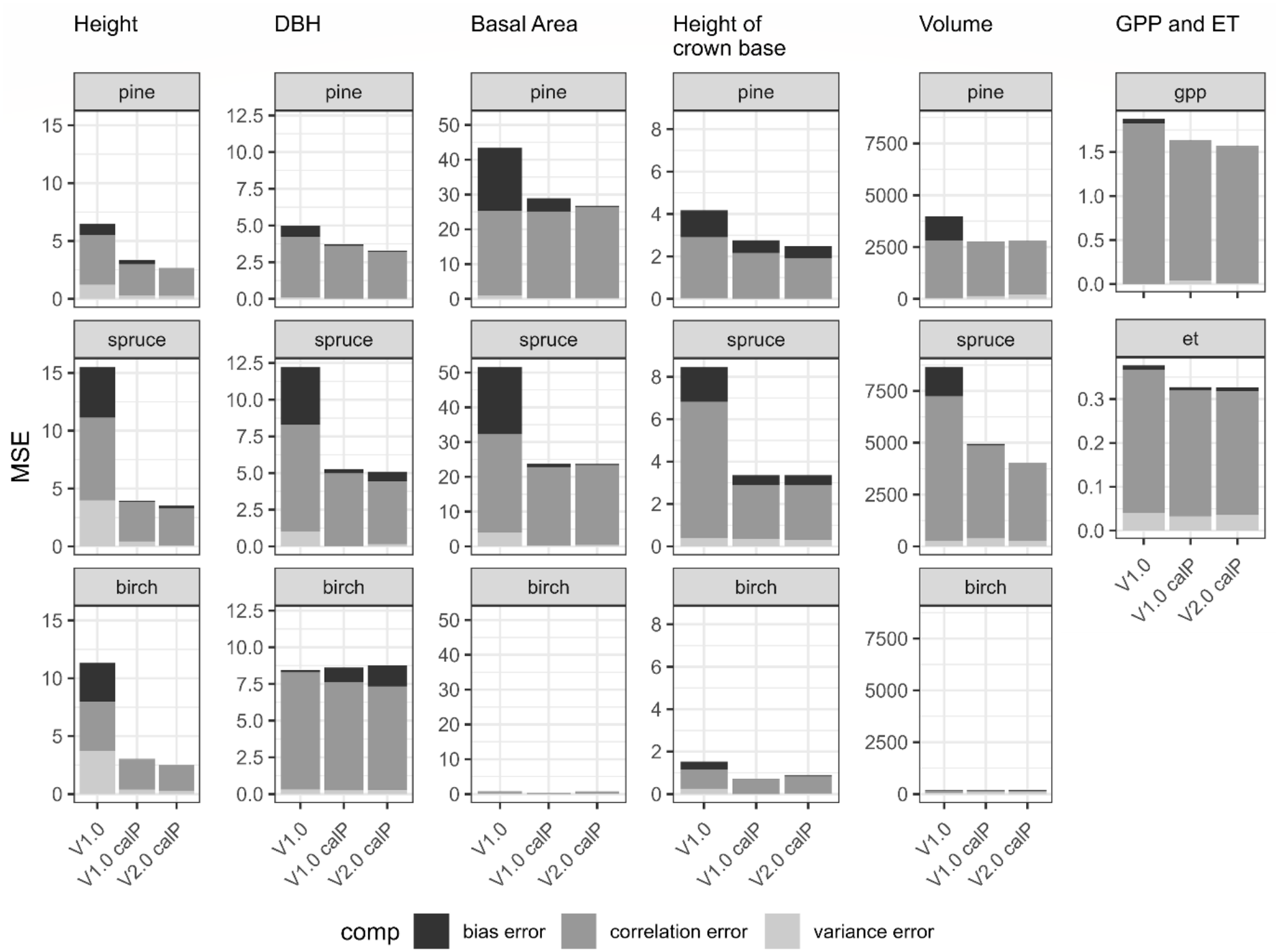
Mean squared error (MSE) decomposition for stand variables (the bars represent the mean square error, with different components: bias error (black), phase shift error or lack of correlation (dark grey), and variance error (light grey)). The rows represent different species and columns represent the simulated variables.

#### 3.1.4. Uncertainty analysis

When only parameter uncertainty was considered, the 95% PI captured only 10–16% of observations for calibrated PREBAS V1.0 and V2.0 across all variables (Figure 9, light grey bars), indicating that parameter uncertainty alone substantially underestimates total predictive uncertainty. Incorporating the observation error model (equation 5) into the total PI improved coverage markedly across both model cases (Figure 9, dark grey bars).

**Figure 9.**
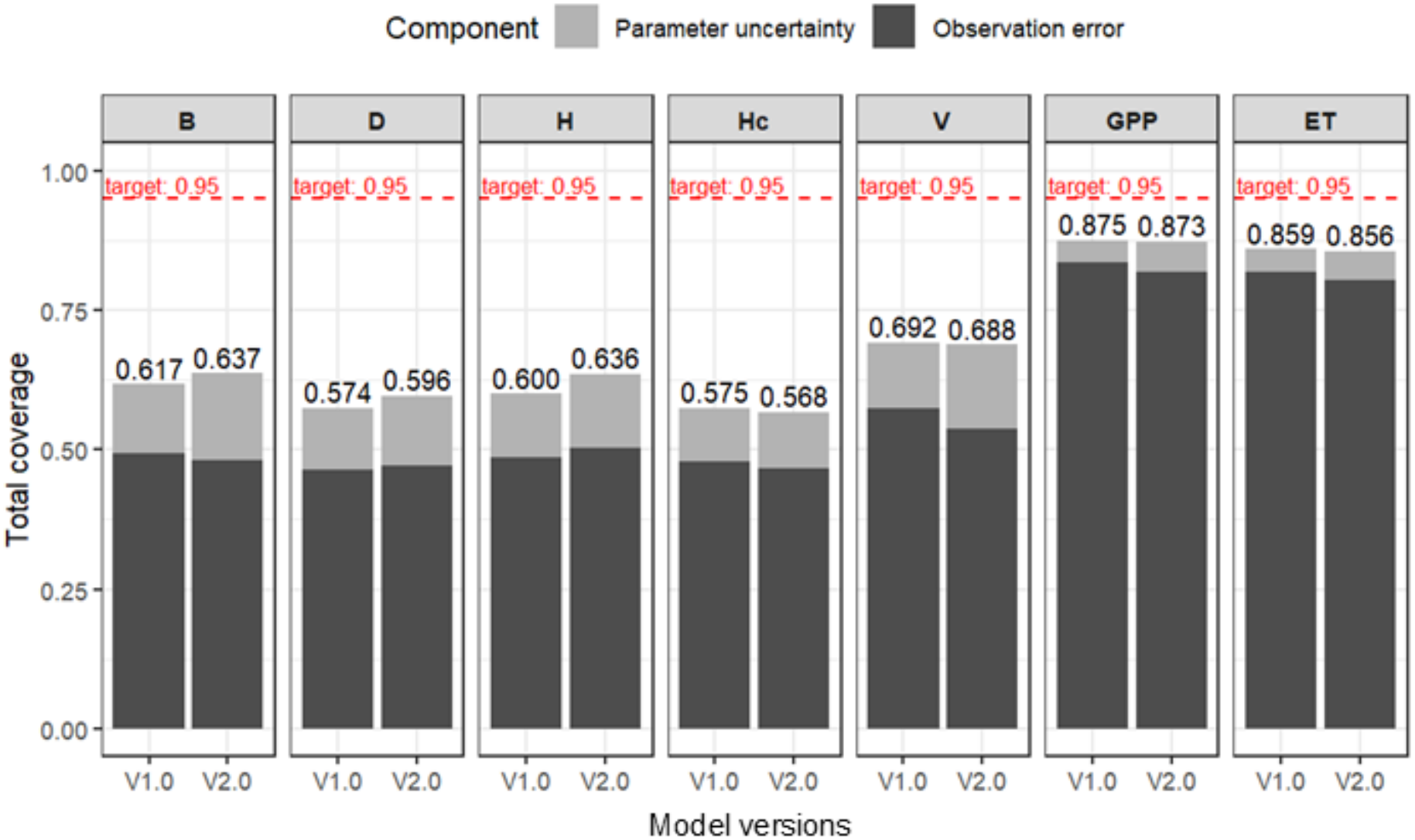
Total 95% posterior predictive interval (PI) coverage probability for seven output variables across two calibrated model versions (PREBAS V1.0 and PREBAS V2.0). Each bar represents the proportion of observations falling within the total PI, decomposed into contributions from parameter uncertainty (light grey segment) and observation error model (dark grey segment), where the total bar height equals the combined coverage. The red dashed line indicates the target coverage of 0.95.

For the calibrated models, total PI coverage ranged from 0.58–0.69 for V1.0 and 0.57–0.69 for V2.0 across different forest structural variables, with volume showing the highest coverage in both versions (0.69). For the fluxes, the coverage was 0.86-0.87 for both calibrated model versions. The total PI coverage remained below the 0.95 target for both calibrated model versions across all variables, indicating that residual structural model error might account for the remaining predictive uncertainty. V2.0 achieved marginally higher total PI coverage than V1.0 for B (0.64 vs 0.62), H (0.63 vs 0.61), and V (0.69 vs 0.69), while performance was comparable for D and Hc, which was consistent with the higher marginal likelihood of V2.0 from the Bayesian model comparison.

### 3.2. Predictions using two versions of PREBAS

#### 3.2.1. Transect runs

The transect runs were carried out with the default management routines to calculate the MAI over a rotation period for pine and spruce. We chose the appropriate yield table for each example site on the transect and compared these values with the calculated MAI for pine and spruce from model simulations (Figure 10). The transect sites 1 to 7 represent a latitudinal gradient from south to north, whereas the site types range from 1 to 5, with 1 being the most productive and 5 being the least fertile sites. The PREBAS and yield table estimates of MAI showed similar trends across the transect. However, the MAI predicted by PREBAS V2.0 was closer to the yield table predictions, especially for spruce and northern pine sites.

**Figure 10.**
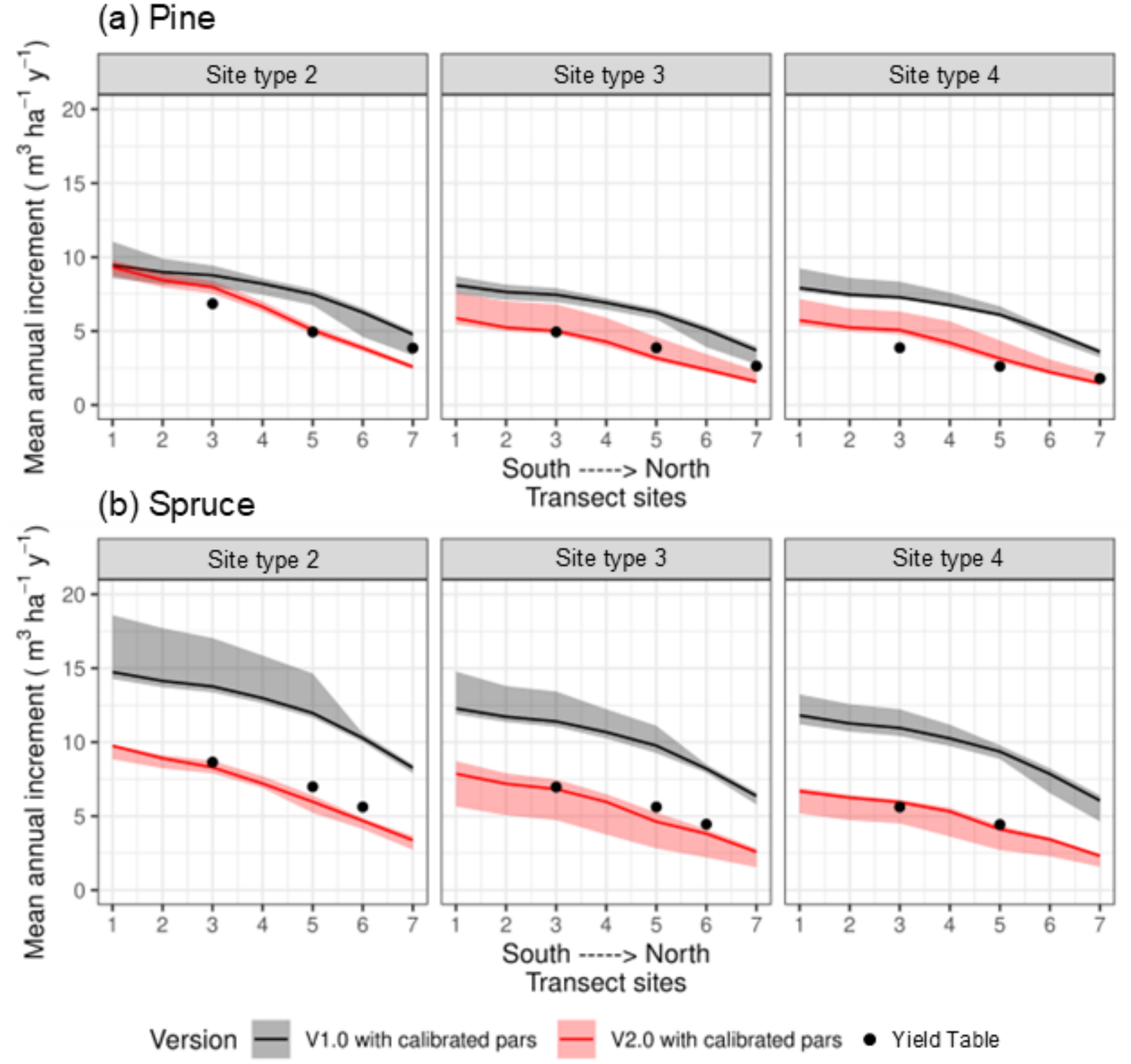
Mean annual increment (MAI) of the rotation estimated by PREBAS V1.0 (black lines), V2.0 (red lines), and yield tables (black dots) along the north-south transect with different site types.

To compare the stand growth and development, a sample of 1000 parameter sets was extracted from the posterior distributions of both model versions. PREBAS simulations were made for 100 years from establishment with no management at 7 transect sites with five site fertility classes using the calibrated parameter sets. The simulated gross growth from the transect run for two model versions is shown as a function of age in figure 11.

**Figure 11.**
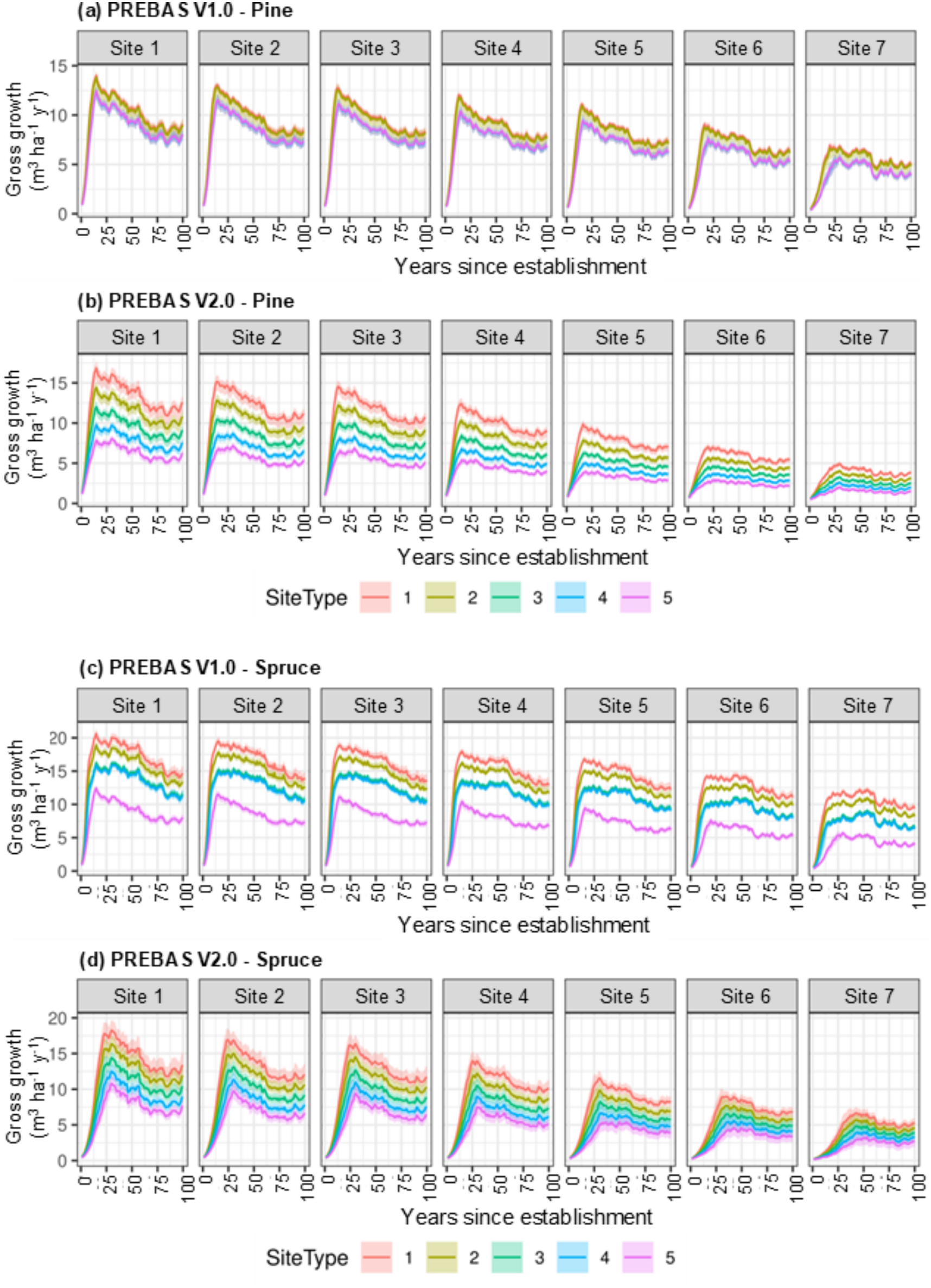
Trends of gross growth (m^3^ ha^-1^ yr^-1^) against the age in even-aged Pine (a and b) and Spruce (c and d) stands at the 7 sites across the south–north transect with different site types.

It was observed that the new version of the model better represented the variations in gross growth arising due to the site type as well as the latitudinal gradient in even-aged pine stands (Figure 11 (a and b)). Similarly, the gross growth in spruce also showed variation due to site type and latitude better in the new version of the model (Figure 11 (c and d)). The gross growth decreased from Site 1 to Site 7 in both model versions and for both species. The decline toward the north was steeper in PREBAS V2.0, which also separated the site types more clearly than V1.0, where some site types almost completely overlapped for spruce. The timing of the peak differed between versions for spruce in V1.0 growth rose rapidly to an early peak, whereas in V2.0 it increased more slowly and peaked later, especially at the northern sites. For pine, the timing of the peak was similar in both versions. After the peak, gross growth declined gradually in both versions.

#### 3.2.2. Regional runs

The regional simulations were conducted for 19 administrative regions of Finland for 2015– 2025. The outputs consisted of yearly values of the modeled variables, which were transformed to per-area values and compared with the regional forest statistics. The results reflected that PREBAS V2.0 performed better than PREBAS V1.0, specifically in the northern regions with lower productivity (Figure 12). There were consistent overestimations in the regional volumes simulated using PREBAS V1.0 (R^2^ = 0.65, NRMSE = 23.1%), which were reduced in PREBAS V2.0 (R^2^ = 0.74, NRMSE = 19.35%). The regional growth was also overestimated by PREBAS V1.0, with higher overestimations in the northern regions. PREBAS V2.0 was able to predict the trends in regional forest growth better (V1.0 R^2^ = 0.71, V2.0 R^2^ = 0.77) with low NRMSE (V1.0 NRMSE = 35.9%, V2.0 NRMSE = 12.76%).

**Figure 12.**
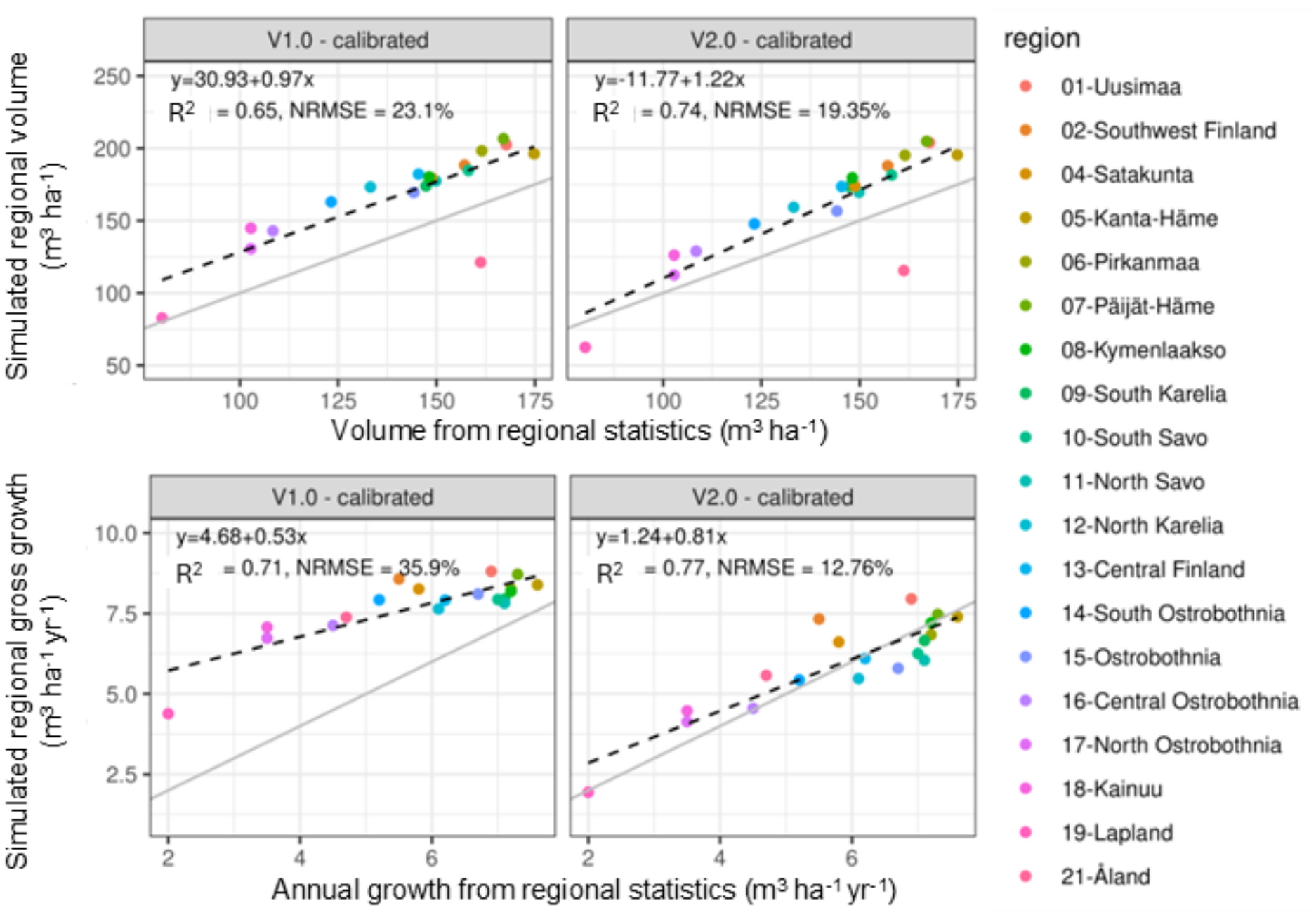
Volume and growth in 19 administrative regions, as observed in 2020 – 2024 (Luke, 2025), against the simulations from the calibrated V1.0 and V2.0 of PREBAS. The solid grey line is the 1:1 line, and the dashed black line is the linear regression fit to the regional values (equation shown in each panel). R² and NRMSE are given for each panel.

## 4. Discussion

We calibrated two versions of the process-based forest model PREBAS using a comprehensive dataset that integrates information from multiple sources and encompasses diverse climatic conditions, species mixtures, and forest management practices. The previous calibrations focused on PRELES and CROBAS models individually and relied primarily on EC data and PGE (n = 299) and a subset of NFI plots (n = 137) (Minunno et al., 2016, 2019). The present analysis incorporates a substantially larger and more diverse dataset, with 912 sites, including PGE, NFI, OGF, and EC measurements, and jointly constrains the carbon, water, and growth dynamics in the model. The study evaluates two successive versions of PREBAS, with refinements in below-ground allocation and fertility-dependent site carrying capacity.

### 4.1. Model calibration and parameter estimates

Bayesian calibration markedly reduced parametric uncertainty in both model versions, indicating strong constraints from the assimilated EC and forest structural data. The structural refinements in PREBAS V2.0 and improved priors contributed to more tightly constrained parameters, as discussed by Van Oijen et al. (2005), who emphasized the value of Bayesian methods for constraining the parameter spaces of process-based models.

Comparing the posterior distributions of the parameters revealed that the CROBAS parameter estimates showed more substantial changes than those of PRELES. Most PRELES parameter estimates remained close to their prior values, which was also reflected by the higher improvements in the simulated forest structural variables, against moderate improvements in simulated fluxes. The photosynthesis part of PREBAS – the PRELES module – did not have any major structural differences in the two versions of PREBAS. The prior parameter values used for this module were based on a previous calibration of PRELES (Minunno et al., 2016) which used EC-based flux data from ten sites across the boreal region. The changes in the posterior distribution of the PRELES parameters can be an effect of the interaction between the PRELES and CROBAS modules and the changes in the forest growth from CROBAS.

The priors for the CROBAS parameters were also well-constrained; the prior parameter values were based on the previous calibration (Minunno et al., 2019), which used PGE and NFI data. However, the CROBAS module has been updated, new sub-models have been added, and some new parameters have been included in the model. The prior parameter values for spruce have been updated (Section S1). The differences in the model versions were also highlighted by the observed posterior values of key physiological parameters, such as fine root longevity (v_R_), root biomass, and crown length-related parameters (β_0_, β_B_, and β_S_). The fine root longevity values were higher than the assumed priors in both model versions. The longer-lived roots imply slower turnover and a lower annual carbon cost of maintaining the root system, which is plausible in cold, nutrient-poor boreal soils (Leppälammi-Kujansuu et al., 2014). The V1.0 fine-root-to-foliage ratios (αR) increased from the most fertile to the least fertile site type in all three species, indicating greater relative investment in roots where nutrients are limiting.

The calibration also revealed species-specific differences in parameter constraints, while pine and spruce parameters were effectively narrowed. The light level at crown base triggering crown rise (cR) was lowest in spruce and highest in pine, highlighting a greater shade tolerance in spruce. Birch differed from the conifers in the traits that distinguish deciduous from evergreen foliage, with higher specific leaf area, leaf longevity, and higher maintenance respiration of foliage and fine roots. Birch parameters remained less constrained, likely due to limited data availability.

Despite some improvements, posterior uncertainty persisted for certain parameters, including the light extinction coefficient (k), growth respiration rate (c), and respiration-related parameters (m_F_, m_R_, and m_W_). The light extinction coefficient (k) is an influential parameter that links canopy structure to ecosystem function. The posterior uncertainty in the value of k for birch might also indicate that there is higher uncertainty in the productivity of birch under variable canopy conditions. This aligns with earlier observations by Minunno et al. (2019), who noted that posterior parameter uncertainties are often limited by data availability and the sensitivity of the model for broadleaf species. In this respect, the inclusion of more broad-leaved forest sites with birch may help better constrain the parameters and reduce the parametric uncertainties.

### 4.2. Impact of calibration on model performance

The model was calibrated using an extensive dataset that covers a wide range of sites, climatic conditions, species composition, and management practices; therefore, the parameters are expected to be generally applicable across Finland. Moreover, the integration of diverse data sources ranging from EC fluxes to forest inventory plots from different sources like long-term inventories from PGE, NFI, and old growth forests with complex structures demonstrates the potential of data assimilation frameworks to bridge the gap between model structure and empirical observations (Cameron et al., 2018; Forrester et al., 2021; Minunno et al., 2013). The model simulations using calibrated parameters displayed consistently enhanced agreement with the observed data. Calibration reduced the overestimation of structural variables observed in V1.0 with priors (Figure 7), suggesting that parameter biases may be the primary cause of discrepancies between the simulated and observed values of the structural variables rather than the model structure.

However, model performance varied across flux sites, and calibration did not uniformly improve simulations at all locations. In particular, the northern flux sites at Sodankylä and Värriö exhibited persistent discrepancies in GPP and ET estimates, with consistent overestimations in GPP and ET at Sodankylä even after calibration. This may reflect the difference arising due to the peculiar vegetation structure present at these sites, in combination with the soil carbon and water dynamics, which is not fully captured by the current formulation of the model. Both Sodankylä and Värriö are sparse Scots pine stands with a ground layer of lichens, mosses, and dwarf shrubs. Sodankylä has a maximum projected LAI of only about 1.2, on sandy podzol, and snow covers the ground for roughly seven and a half months of the year (FMI, 2025). These conditions differ from those of the southern and central sites that dominate the calibration data, highlighting the need to expand the calibration dataset to include more northern observations.

The MSE decomposition further showed that the reductions in errors were observed not only in total MSE but also in its bias and variance components (Figure 8), reflecting that the calibrated models better represented the variability in the data. The daily fluxes also exhibited a small reduction in the bias and correlation errors, reaffirming the robustness of the PRELES parameters. The simulations using the calibrated model parameters showed comparable performance for both versions of the model.

The uncertainty analysis revealed that parameter uncertainty alone substantially underestimates total predictive uncertainty in PREBAS, with the parameter-only 95% posterior predictive intervals capturing only 10–16% of observations across all variables for both calibrated model versions. This showed that the parameter uncertainty alone is insufficient to characterize total predictive uncertainty in process-based forest models (Minunno et al., 2019; Van Oijen et al., 2005). PREBAS is a complex process-based model with many interacting parameters, and the 912-site calibration dataset, while extensive, cannot fully constrain all sources of variability in forest structural dynamics. Incorporating the observation error model into the total predictive interval improved coverage markedly. The higher coverage for flux variables compared to structural variables suggests that the linear error model adequately characterized the dominant sources of uncertainty in EC flux measurements, where instrument noise, footprint variability, and gap-filling uncertainty contribute substantially to observation error (Lasslop et al., 2008). For structural variables, the observation error model captures measurement uncertainty but cannot account for the additional variability arising from differences in stand history, management, and local site conditions across the calibration sites, which are the sources of variability that are not explicitly represented in the model structure. PREBAS V2.0 achieved marginally higher total PI coverage than PREBAS V1.0 for B, H, and V, consistent with its higher marginal likelihood from the Bayesian model comparison.

These findings underscore the broader importance of calibration in model development and refining model behavior, thereby enhancing predictive performance and reducing parametric uncertainty (Cameron et al., 2018; Minunno et al., 2019; Van Oijen et al., 2005). However, a key limitation arises from the strength of the calibration process and its dependence on the calibration dataset. While both PREBAS V1.0 and PREBAS V2.0 showed comparable performances when evaluated against the calibration data, this agreement may in part reflect a degree of model fitting to the input conditions. Under conditions that differ from those in the calibration dataset, such as different species compositions, disturbance regimes, the model’s predictive performance could be variable.

### 4.3. Model performance across Finland

Beyond site-level calibration, PREBAS model versions were evaluated along a transect representing a latitudinal gradient and across various administrative regions of Finland to assess their performance and generality. These simulations served as a complementary test of model behavior under varying climatic and site conditions, offering insight into how well the calibrated parameters generalize beyond the calibration sites.

The simulations across the south–north transect across Finland provided additional evidence of enhanced performance of PREBAS V2.0 when comparing the MAI from empirical yield tables, especially for northern spruce and pine sites. The gross growth trajectories simulated with PREBAS V2.0 captured the site fertility and latitudinal effects better than V1.0 (Figure 11). This may be attributed to the changes in the Reineke parameters and the improved priors, especially for spruce in the new version of the model. This pattern is consistent with the observed dependence of Finnish forest growth on site productivity and regional climate.

The age-related trend with rapid increase in gross growth during early development, followed by a gradual decline in gross growth. This trend in gross growth is similar to the results presented by Mehtätalo et al. (2025). Using the NFI data, they demonstrated that gross growth typically peaks between 25 and 50 years of age across most regions of Finland. Their analysis linked this behaviour to the balance between GPP, which increases with the increase in canopy area, and respiration, which increases with accumulated stemwood volume. In the transect runs, the lower peak and steeper decline at northern sites in PREBAS V2.0 reflect the lower site productivity and reduced GPP at higher latitudes. The larger uncertainty in gross growth for young spruce stands also aligns with the high variability observed in NFI data for early stand development, when canopy closure is incomplete and stand-level differences in density and site conditions are most pronounced.

The clearer separation of site fertility classes in PREBAS V2.0 further supports its improved structural representation. This matches NFI-based evidence showing that site fertility is a dominant driver of growth variation across Finland, with the most fertile mineral soils producing gross growth rates several times higher than the peatlands at peak growth age (Mehtätalo et al., 2025).

At the regional scale, PREBAS V2.0 demonstrated a better fit with observed forest statistics across Finland’s administrative regions. Despite the calibration dataset lacking representative sites in the northern region, the consistent overestimations in volume and growth by V1.0, particularly in the northern regions with lower productivity, were substantially reduced in V2.0. The ability of PREBAS V2.0 to capture spatial heterogeneity in forest dynamics makes it a valuable tool for national-scale assessments.

## 5. Conclusions

We calibrated the coupled PREBAS model with a Bayesian approach, using EC fluxes and inventory data from 912 sites across Finland, and evaluated two model versions at two levels. Model fit was assessed by how well the simulations matched the flux and stand observations, using MSE decomposition and posterior predictive coverage. Model behavior was assessed through transect and regional simulations, which tested whether the calibrated models reproduced known ecological patterns that were not used in the calibration. Combining these two levels with a formal Bayesian model comparison gave a more complete picture than testing against observations alone, and it produced findings that are essential for model development and testing and that apply beyond PREBAS.

PREBAS V1.0 and V2.0 fitted the calibration data about equally well, but V2.0, with its refined belowground allocation and fertility dependent carrying capacity, had the higher marginal likelihood, showed stronger reductions in parameter uncertainty owing to the updated structure and refined priors, and reproduced the transect and regional patterns more closely, particularly in the less productive northern regions. This implied that a similar fit could hide different model behaviors. The calibration also showed that parameter uncertainty alone is not an accurate estimate of predictive uncertainty. Intervals that included only parameter uncertainty covered 10 to 16% of the observations, and coverage stayed below the 0.95 target even with the observation error model, so part of the remaining error comes from model structure, and reporting only the posterior parameter spread would not give a complete picture.

The dependence of calibrated models on their calibration inputs underscores the need for diverse and representative datasets and for model testing in different ecological settings. In this study the birch parameters stayed poorly constrained and GPP and ET were overestimated at the northern flux sites, which were the species and locations with the least calibration data. Broadleaved and mixed stands, northern EC sites and independent validation sites are therefore the most direct way to improve the model, and they should guide future data assimilation.

PREBAS provides a framework to support scenario analyses of forest management, given the sensitivity of boreal ecosystems to climate change. Its improved calibration, structural refinements and predictive performance support its use in both stand level management and regional forest assessments. The calibration and assessment framework presented here can also be applied to other process-based vegetation models.

## Acknowledgements

This research was funded by the Academy of Finland under the ForClimate (Managing Forests for Climate Change Mitigation) project (Grant No. 347793). Finnish Meteorological Institute acknowledges the Ministry of Transport and Communications through the Integrated Carbon Observing System (ICOS) research and ICOS Finland and the ACCC Flagship funding at the Research Council of Finland (grant no. 357904, 359342, 374289). The authors would like to thank the ICOS Carbon Portal for providing the ecosystem eddy covariance data used in this study, specifically the ICOS ETC L2 ARCHIVE products. We thank the principal investigators and station teams of the ICOS sites Hyytiälä, Lettosuo, and Värriö for making the data available on the ICOS Carbon Portal, and Sodankylä station for providing the data used in the study.

## Notes

### Competing Interest Statement

The authors have declared no competing interest.

## References

Aalto, J., Pirinen, P., & Jylhä, K. (2016). New gridded daily climatology of Finland: Permutation-based uncertainty estimates and temporal trends in climate. Journal of Geophysical Research: Atmospheres, 121(8), 3807–3823. 10.1002/2015JD024651

Battaglia, M., Sands, P., White, D., & Mummery, D. (2004). CABALA: A linked carbon, water and nitrogen model of forest growth for silvicultural decision support. *Forest Ecology and Management, Synthesis of the Physiological, Environmental*, Genetic and Silvicultural Determinants of the Growth and Productivity of Eucalypts in Plantations., 193(1), 251–282. 10.1016/j.foreco.2004.01.033

Cajander, A. (1949). Forest types and their significance. Acta For Fenn, 56, 1–71.

Cameron, D., Flechard., C., & Van Oijen, M. (2018). Calibrating a process-based forest model with a rich observational dataset at 22 European forest sites. Biogeosciences Discussions, 1–42. 10.5194/BG-2018-156

Dewar, R. C. (1996). The Correlation between Plant Growth and Intercepted Radiation: An Interpretation in Terms of Optimal Plant Nitrogen Content. Annals of Botany, 78(1), 125–136. 10.1006/anbo.1996.0104

Dietze, M. C. (2017). Prediction in ecology: A first-principles framework. Ecological Applications, 27(7), 2048–2060. 10.1002/eap.1589

Duursma, R. A., Mäkelä, A., Reid, D. E. B., Jokela, E. J., Porté, A. J., & Roberts, S. D. (2010). Self-shading affects allometric scaling in trees. Functional Ecology, 24(4), 723–730. 10.1111/j.1365-2435.2010.01690.x

Fer, I., Shiklomanov, A., Novick, K. A., Gough, C. M., Arain, M. A., Chen, J., Murphy, B., Desai, A. R., & Dietze, M. C. (2021). Capturing site-to-site variability through Hierarchical Bayesian calibration of a process-based dynamic vegetation model (p. 2021.04.28.441243). bioRxiv. 10.1101/2021.04.28.441243

FMI. (2025, September 16). Sodankylä forest (ICOS tower). Finnish Meteorological Institute. https://en.ilmatieteenlaitos.fi/ghg-sodankylaicos

Fontes, L., Bontemps, J.-D., Bugmann, H., Oijen, M. V., Gracia, C., Kramer, K., Lindner, M., Rötzer, T., & Skovsgaard, J. P. (2010). Models for supporting forest management in a changing environment. Forest Systems, 19, 8–29. 10.5424/fs/201019S-9315

Forrester, D. I., Hobi Martina L., Mathys Amanda S., Stadelmann Golo, & Trotsiuk Volodymyr. (2021). Calibration of the process-based model 3-PG for major central European tree species. European Journal of Forest Research, 140(4), 847–868. 10.1007/S10342-021-01370-3

Franklin, O. (2007). Optimal nitrogen allocation controls tree responses to elevated CO2—Franklin— 2007—New Phytologist—Wiley Online Library. https://nph.onlinelibrary.wiley.com/doi/full/10.1111/j.1469-8137.2007.02063.x

Gelman, A., Carlin, J. B., Stern, H. S., Dunson, D. B., Vehtari, A., & Rubin, D. B. (n.d.). Bayesian Data Analysis Third edition (with errors fixed as of 20 February 2025).

Gelman, A., Carlin, J. B., Stern, H. S., & Rubin, D. B. (2003). *Bayesian Data Analysis* (2nd ed.). Chapman and Hall/CRC. 10.1201/9780429258480

Gelman, A., & Rubin, D. B. (1992). Inference from Iterative Simulation Using Multiple Sequences. Statistical Science, 7(4), 457–472. 10.1214/ss/1177011136

Gonzalez-Benecke, C. A., Jokela, E. J., Cropper, W. P., Bracho, R., & Leduc, D. J. (2014). Parameterization of the 3-PG model for Pinus elliottii stands using alternative methods to estimate fertility rating, biomass partitioning and canopy closure. Forest Ecology and Management, 327, 55–75. 10.1016/j.foreco.2014.04.030

Härkönen, S., Pulkkinen, M., Duursma, R., & Mäkelä, A. (2010). Estimating annual GPP, NPP and stem growth in Finland using summary models. Forest Ecology and Management, 259(3), 524–533. 10.1016/j.foreco.2009.11.009

Hartig, F., Dyke, J., Hickler, T., Higgins, S. I., O’Hara, R. B., Scheiter, S., & Huth, A. (2012). Connecting dynamic vegetation models to data – an inverse perspective. Journal of Biogeography, 39(12), 2240–2252. 10.1111/j.1365-2699.2012.02745.x

Helmisaari, H.-S., Derome, J., Nöjd, P., & Kukkola, M. (2007). Fine root biomass in relation to site and stand characteristics in Norway spruce and Scots pine stands. Tree Physiology, 27(10), 1493–1504. 10.1093/treephys/27.10.1493

Hu, M., Minunno, F., Peltoniemi, M., Akujärvi, A., & Mäkelä, A. (2023). Testing the application of process-based forest growth model PREBAS to uneven-aged forests in Finland. Forest Ecology and Management, 529, 120702. 10.1016/j.foreco.2022.120702

Ilomäki, S., Nikinmaa, E., & Mäkelä, A. (2003). Crown rise due to competition drives biomass allocation in silver birch. Canadian Journal of Forest Research, 33(12), 2395–2404. 10.1139/x03-164

Junttila, V., Minunno, F., Peltoniemi, M., Forsius, M., Akujärvi, A., Ojanen, P., & Mäkelä, A. (2023). Quantification of forest carbon flux and stock uncertainties under climate change and their use in regionally explicit decision making: Case study in Finland. Ambio, 52(11), 1716–1733. 10.1007/s13280-023-01906-4

Kalliokoski, T., Mäkelä, A., Fronzek, S., Minunno, F., & Peltoniemi, M. (2018). Decomposing sources of uncertainty in climate change projections of boreal forest primary production. Agricultural and Forest Meteorology, 262, 192–205. 10.1016/j.agrformet.2018.06.030

Kantola, A., & Mäkelä, A. (2006). Development of biomass proportions in Norway spruce (Picea abies [L.] Karst.). Trees, 20(1), 111–121. 10.1007/s00468-005-0018-2

Kärkkäinen, M. (2007). Puun rakenne ja ominaisuudet (Wood Structure and Properties, in Finnish). Metsäkustannus, Helsinki.

Kass, R. E., & and Raftery, A. E. (1995). Bayes Factors. Journal of the American Statistical Association, 90(430), 773–795. 10.1080/01621459.1995.10476572

Kobayashi, K., & Salam, M. U. (2000). Comparing Simulated and Measured Values Using Mean Squared Deviation and its Components. Agronomy Journal, 92(2), 345–352. 10.2134/agronj2000.922345x

Kolari, P., Aalto, P., Keronen, P., Kulmala, L., & Sahoo, G. (2026). ETC L2 ARCHIVE from Varrio, 2016–2025. Ecosystem Thematic Centre. https://hdl.handle.net/11676/-62XeWPFJHiG_yJGvlljdZ9g

Korkiakoski, M., Aaltonen, H., Aurela, M., Hatakka, J., Laurila, T., Lohila, A., Rainne, J., & Tuovinen, J.-P. (2026). ETC L2 ARCHIVE from Lettosuo, 2010–2025. Ecosystem Thematic Centre. https://hdl.handle.net/11676/DSLRwJxpEYeQ0J_AEAmvHF3s

Laasasenaho, J. (1982). Taper curve and volume functions for pine, spruce and birch. Metsäntutkimuslaitos. https://jukuri.luke.fi/handle/10024/522516

Landsberg, J. (2003). Modelling forest ecosystems: State of the art, challenges, and future directions. Canadian Journal of Forest Research, 33(3), 385–397. 10.1139/x02-129

Lasslop, G., Reichstein, M., Kattge, J., & Papale, D. (2008). Influences of observation errors in eddy flux data on inverse model parameter estimation. Biogeosciences, 5(5), 1311–1324. 10.5194/bg-5-1311-2008

Leppälammi-Kujansuu, J., Aro, L., Salemaa, M., Hansson, K., Kleja, D. B., & Helmisaari, H.-S. (2014). Fine root longevity and carbon input into soil from below- and aboveground litter in climatically contrasting forests. Forest Ecology and Management, 326, 79–90. 10.1016/j.foreco.2014.03.039

Lonsdale, J., Minunno, F., Mencuccini, M., & Perks, M. (2015). Bayesian calibration and Bayesian model comparison of a stand level dynamic growth model for Sitka spruce and Scots pine. Forestry, 88(3), 326–335. 10.1093/forestry/cpv003

Luke. (2025). Helsinki: Natural Resources Institute Finland [referred: 25.11.2025] (Version 14/11/2025) [Data set]. https://www.luke.fi/en/statistics/forest-resources-statistics-discontinued/forest-resources-by-region

Mahnken, M., Cailleret, M., Collalti, A., Trotta, C., Biondo, C., D’Andrea, E., Dalmonech, D., Marano, G., Mäkelä, A., Minunno, F., Peltoniemi, M., Trotsiuk, V., Nadal-Sala, D., Sabaté, S., Vallet, P., Aussenac, R., Cameron, D. R., Bohn, F. J., Grote, R., … Reyer, C. P. O. (2022). Accuracy, realism and general applicability of European forest models. Global Change Biology, 28(23), 6921–6943. 10.1111/gcb.16384

Mäkelä, A. (1997). A Carbon Balance Model of Growth and Self-Pruning in Trees Based on Structural Relationships. Forest Science, 43(1), 7–24. 10.1093/forestscience/43.1.7

Mäkelä, A., Minunno, F., Kujala, H., Kosenius, A.-K., Heikkinen, R. K., Junttila, V., Peltoniemi, M., & Forsius, M. (2023). Effect of forest management choices on carbon sequestration and biodiversity at national scale. Ambio, 52(11), 1737–1756. 10.1007/s13280-023-01899-0

Mäkelä, A., Pulkkinen, M., Kolari, P., Lagergren, F., Berbigier, P., Lindroth, A., Loustau, D., Nikinmaa, E., Vesala, T., & Hari, P. (2008). Developing an empirical model of stand GPP with the LUE approach: Analysis of eddy covariance data at five contrasting conifer sites in Europe. Global Change Biology, 14(1), 92–108. 10.1111/j.1365-2486.2007.01463.x

Mäkelä, A., Pulkkinen, M., & Mäkinen, H. (2016). Bridging empirical and carbon-balance based forest site productivity – Significance of below-ground allocation. Forest Ecology and Management, 372, 64–77. 10.1016/j.foreco.2016.03.059

Mäkelä, A., Tian, X., Repo, A., Ilvesniemi, H., Marshall, J., Minunno, F., Näsholm, T., Schiestl-Aalto, P., & Lehtonen, A. (2022). Do mycorrhizal symbionts drive latitudinal trends in photosynthetic carbon use efficiency and carbon sequestration in boreal forests? Forest Ecology and Management, 520, 120355. 10.1016/j.foreco.2022.120355

Mäkinen, H., & Isomäki, A. (2004). Thinning intensity and growth of Norway spruce stands in Finland. Forestry: An International Journal of Forest Research, 77(4), 349–364. 10.1093/forestry/77.4.349

Mäkisara, K., Katila, M., & Peräsaari, J. (2019). The Multi-Source National Forest Inventory of Finland – methods and results 2015. Luonnonvarakeskus. https://jukuri.luke.fi/handle/10024/543826

Mammarella, I., Aalto, J., Back, J., Kolari, P., Laakso, H., Levula, J., Matilainen, T., Pihlatie, M., Pumpanen, J., Ryhti, K., Taipale, R., Thomas, A., & Vesala, T. (2026). Fluxnet Archive Product from Hyytiala, 1997-01-01–2026-09-06. Ecosystem Thematic Centre. https://hdl.handle.net/11676/ZcRUMOt7xGz-h-IHMeooad6z

Mehtätalo, L., Räty, M., & Mehtätalo, J. (2025). A new growth curve and fit to the National Forest Inventory data of Finland. Ecological Modelling, 501, 111006. 10.1016/j.ecolmodel.2024.111006

Metropolis, N., Rosenbluth, A. W., Rosenbluth, M. N., Teller, A. H., & Teller, E. (1953). Equation of State Calculations by Fast Computing Machines. The Journal of Chemical Physics, 21(6), 1087–1092. 10.1063/1.1699114

Minunno, F., Peltoniemi, M., Härkönen, S., Kalliokoski, T., Makinen, H., & Mäkelä, A. (2019). Bayesian calibration of a carbon balance model PREBAS using data from permanent growth experiments and national forest inventory. Forest Ecology and Management, 440, 208–257. 10.1016/j.foreco.2019.02.041

Minunno, F., Peltoniemi, M., Launiainen, S., Aurela, M., Lindroth, A., Lohila, A., Mammarella, I., Minkkinen, K., & Mäkelä, A. (2016). Calibration and validation of a semi-empirical flux ecosystem model for coniferous forests in the Boreal region. Ecological Modelling, 341, 37–52. 10.1016/j.ecolmodel.2016.09.020

Minunno, F., van Oijen, M., Cameron, D. R., Cerasoli, S., Pereira, J. S., & Tomé, M. (2013). Using a Bayesian framework and global sensitivity analysis to identify strengths and weaknesses of two process-based models differing in representation of autotrophic respiration. Environmental Modelling & Software, 42, 99–115. 10.1016/j.envsoft.2012.12.010

Oker-Blom, P. (1985). Photosynthesis of a scots pine shoot: Simulation of the irradiance distribution and photosynthesis of a shoot in different radiation fields. Agricultural and Forest Meteorology, 34(1), 31–40. 10.1016/0168-1923(85)90052-8

Peltoniemi, M., & Mäkipää, R. (2011). Quantifying distance-independent tree competition for predicting Norway spruce mortality in unmanaged forests. Forest Ecology and Management, 261(1), 30–42. 10.1016/j.foreco.2010.09.019

Peltoniemi, M., Pulkkinen, M., Aurela, M., Pumpanen, J., Kolari, P., & Mäkelä, A. (2015). A semi-empirical model of boreal-forest gross primary production, evapotranspiration, and soil water—Calibration and sensitivity analysis. https://helda.helsinki.fi/items/dbf00005-2a20-463a-bb8d-b7352a37b054

Pétron, G., Handley, P., Hakala, J., Kofler, J., Thoning, K. W., Crotwell, A., Clarke, A., Fernandez, J., Crocker, I., Burgener, R., Thomas, B., Colton, A., Jordan, S., Longren, L., Doneghey, M., Trudeau, M., Mefford, T., DeVogel, S., Searle, A., … Mund, J. (2026). Atmospheric carbon dioxide dry air mole fractions from continuous measurements at Mauna Loa, Hawaii, Utqiaġvik, Alaska, American Samoa and South Pole, 1973–present (Version 2026-06-04) [Dataset] (Versions 2026-06-04) [Data set]. NOAA Global Monitoring Laboratory. 10.15138/yaf1-bk21

Pietsch, S. A., Hasenauer, H., & Thornton, P. E. (2005). BGC-model parameters for tree species growing in central European forests. Forest Ecology and Management, 211(3), 264–295. 10.1016/j.foreco.2005.02.046

Pirinen, P., Lehtonen, I., Heikkinen, R. K., Aapala, K., & Aalto, J. (2022). Daily gridded evapotranspiration data for Finland for 1981–2020. Ilmastokatsaus, 4(2), 35–37. 10.35614/ISSN-2341-6408-IK-2022-11-RL

Pretzsch, H. (2006). Species-specific allometric scaling under self-thinning: Evidence from long-term plots in forest stands. Oecologia, 146(4), 572–583. 10.1007/s00442-005-0126-0

Raj, R., van der Tol, C., Hamm, N. A. S., & Stein, A. (2016). Bayesian integration of flux tower data into a process-based simulator for quantifying uncertainty in simulated output. Geoscientific Model Development, 11(1), 83–101. 10.5194/GMD-11-83-2018

Reyer, C. (2015). Forest Productivity Under Environmental Change—A Review of Stand-Scale Modeling Studies. Current Forestry Reports, 1(2), 53–68. 10.1007/s40725-015-0009-5

Reyer, C. P. O., Flechsig, M., Lasch-Born, P., & van Oijen, M. (2016). Integrating parameter uncertainty of a process-based model in assessments of climate change effects on forest productivity. Climatic Change, 137(3), 395–409. 10.1007/s10584-016-1694-1

Ryan, M. G. (1995). Foliar maintenance respiration of subalpine and boreal trees and shrubs in relation to nitrogen content. Plant, Cell & Environment, 18(7), 765–772. 10.1111/j.1365-3040.1995.tb00579.x

Ryan, M. G. (2013). Three decades of research at Flakaliden advancing whole-tree physiology, forest ecosystem and global change research. Tree Physiology, 33(11), 1123–1131. 10.1093/treephys/tpt100

Sivia, D., Skilling, J., Sivia, D., & Skilling, J. (2006). Data Analysis: A Bayesian Tutorial (Second Edition, Second Edition). Oxford University Press.

ter Braak, C. J. F., & Vrugt, J. A. (2008). Differential Evolution Markov Chain with snooker updater and fewer chains. Statistics and Computing, 18(4), 435–446. 10.1007/s11222-008-9104-9

Thum, T., Aalto, T., Laurila, T., Aurela, M., Lindroth, A., & Vesala, T. (2008). Assessing seasonality of biochemical CO_2_ exchange model parameters from micrometeorological flux observations at boreal coniferous forest. Biogeosciences, 5(6), 1625–1639. 10.5194/bg-5-1625-2008

Ťupek, B., Mäkipää, R., Heikkinen, J., Peltoniemi, M., Ukonmaanaho, L., Hokkanen, T., Nöjd, P., Nevalainen, S., Lindgren, M., & Lehtonen, A. (2015). Foliar turnover rates in Finland— Comparing estimates from needle-cohort and litterfall-biomass methods. Boreal Environment Research, 20, 283–304.

Valentine, H. T., & Mäkelä, A. (2005). Bridging process-based and empirical approaches to modeling tree growth. Tree Physiology, 25(7), 769–779. 10.1093/treephys/25.7.769

Valentine, H. T., & Mäkelä, A. (2012). Modeling forest stand dynamics from optimal balances of carbon and nitrogen—Valentine—2012—New Phytologist—Wiley Online Library. https://nph.onlinelibrary.wiley.com/doi/10.1111/j.1469-8137.2012.04123.x

van Oijen, M. (2017). Bayesian Methods for Quantifying and Reducing Uncertainty and Error in Forest Models. Current Forestry Reports, 3(4), 269–280. 10.1007/s40725-017-0069-9

van Oijen, M., Cameron, D. R., Butterbach-Bahl, K., Farahbakhshazad, N., Jansson, P.-E., Kiese, R., Rahn, K.-H., Werner, C., & Yeluripati, J. B. (2011). A Bayesian framework for model calibration, comparison and analysis: Application to four models for the biogeochemistry of a Norway spruce forest. Agricultural and Forest Meteorology, 151(12), 1609–1621. 10.1016/j.agrformet.2011.06.017

van Oijen, M., Reyer, C., Bohn, F. J., Cameron, D. R., Deckmyn, G., Flechsig, M., Härkönen, S., Hartig, F., Huth, A., Kiviste, A., Lasch, P., Mäkelä, A., Mette, T., Minunno, F., & Rammer, W. (2013). Bayesian calibration, comparison and averaging of six forest models, using data from Scots pine stands across Europe. Forest Ecology and Management, 289, 255–268. 10.1016/j.foreco.2012.09.043

Van Oijen, M., Rougier, J., & Smith, R. (2005). Bayesian calibration of process-based forest models: Bridging the gap between models and data. Tree Physiology, 25(7), 915–927. 10.1093/treephys/25.7.915

Vuokila, Y., & Väliaho, H. (1980). Viljeltyjen havumetsiköiden kasvatus mallit. [Growth and yield models for conifer cultures in Finland].: 99.2. Metsäntutkimuslaitoksen julkaisuja. [In Finnish with English summary]. http://urn.fi/URN:NBN:fi-metla-201207171129.

