## Supplementary materials for "Bayesian calibration of process-based model PREBAS using multi-source data"


### S1. Changes in Prior Parameter Values

#### S1.1. Spruce Foliage Parameters

The pipe model parameter for spruce ($\rho_{f2}$) has been made considerably larger than before, in order to obtain predictions of foliage mass of the correct order of magnitude. Some other parameters values were also changed to maintain realistic model behaviour following this change. Most important parameters that required adjustment in the values were $\xi$ and the light level at which the crowns start to rise. Given that there is much more foliage in the canopy, canopy photosynthesis tends to increase, particularly in young stands. This could be controlled by changing specific leaf area (SLA). However, that change would lead to smaller shade cast by spruce at the same time, which is not ideal for mixed canopies. Theoretically, photosynthesis is limited by the capacity of foliage to utilise light, which may be less than predicted by the potential availability of light. Especially in the case of shade-tolerant trees such as Norway spruce, this capacity may be limiting in high light. This can be modelled using a maximum capacity per unit foliage mass.

The s0scale parameter functions so as to limit the rate of photosynthesis in full light. The Lambert-Beer equation estimates photosynthesis as follows:

$$P = P_0(1 - \exp(-k \, a_{SL} W_f))$$

Here, the initial slope of the function (i.e., the slope when foliage mass $W_f = 0$) is

$$s_0 = P_0 k \, a_{SL} W_f$$

From here we can see that leaf-mass specific photosynthesis in full light is $P_0 k\ a_{SL}$. We can limit this by setting a maximum possible value, which should be related to $P_0$ which depends on the environment. So we have defined the maximum as

$$s_{0,max} = s_{0,scale} P_0 k\ a_{SL} W_f$$

where $s_{0,scale} < 1$ is a parameter.

Updated foliage-related parameter values for spruce are given in Table S1.1.

**Table S1.1.** Changes in spruce foliage-related parameter values between V1.0 and V2.0.

| pCROB index | Parameter | Symbol | New value | Old value |
| --- | --- | --- | --- | --- |
| [15, 2] | Ratio of foliage mass to cross-sectional area at crown base | $\rho_{f2}$ | 300 | 200 |
| [1, 2] | Light level at crown base that prompts full crown rise | $cR$ | 0.1 | 0.158 |
| [38, 2] | Coefficient of the foliage mass–crown length scaling equation ($W_f = \xi \times {L_c}^z$) | $\xi$ (ksi) | 0.1 | 0.08 |
| [18, 2] | Maximum photosynthetic capacity per unit foliage mass | s0scale | 0.3 | 0.4 |

### S1.2. Other Spruce Parameter Changes

Additional modifications to spruce prior parameter values were made to maintain realistic model dynamics following the foliage parameter changes described above. These are summarised in Table S1.2.

**Table S1.2.** Additional modifications to spruce prior parameter values in V2.0.

| pCROB index | Parameter | Symbol | New value | Old value |
| --- | --- | --- | --- | --- |
| [6, 2] | Fine root longevity (yr) | $v_R$ | 1.2 | 1.76 |
| [9, 2] | Maintenance respiration rate of fine roots | $m_R$ | 0.4 | 0.5 |
| [12, 2] | Ratio of coarse root biomass to above-ground sapwood biomass | $\beta_0$ | 0.2 | 0.256 |
| [13, 2] | Ratio of mean branch pipe length to crown length | $\beta_B$ | 0.4 | 0.5 |
| [14, 2] | Ratio of mean pipe length in stem above crown base to crown length | $\beta_S$ | 0.6 | 0.466 |
| [2, 2] | Wood density (kg C / m3) | $\rho_w$ | 175 | 183 |

| | | | | |
|---|---|---|---|---|
| [19, 2] | Exponent to derive crown width from crown length | x | 0.7 | 0.6 |

### S2. Correlations between posterior parameters

Correlation analysis of posterior parameters is a standard component of Bayesian model evaluation, providing insight into the extent to which individual parameters are constrained independently by the data versus jointly determined through their combined effect on model output. The joint posterior distributions of both model versions revealed that the number of parameter pairs showing strong correlations ($|r| > 0.7$) remained limited in both model versions. The notable correlations were observed in only three to four pairs out of the full parameter set in each case (Figure S2.1 and S2.2).

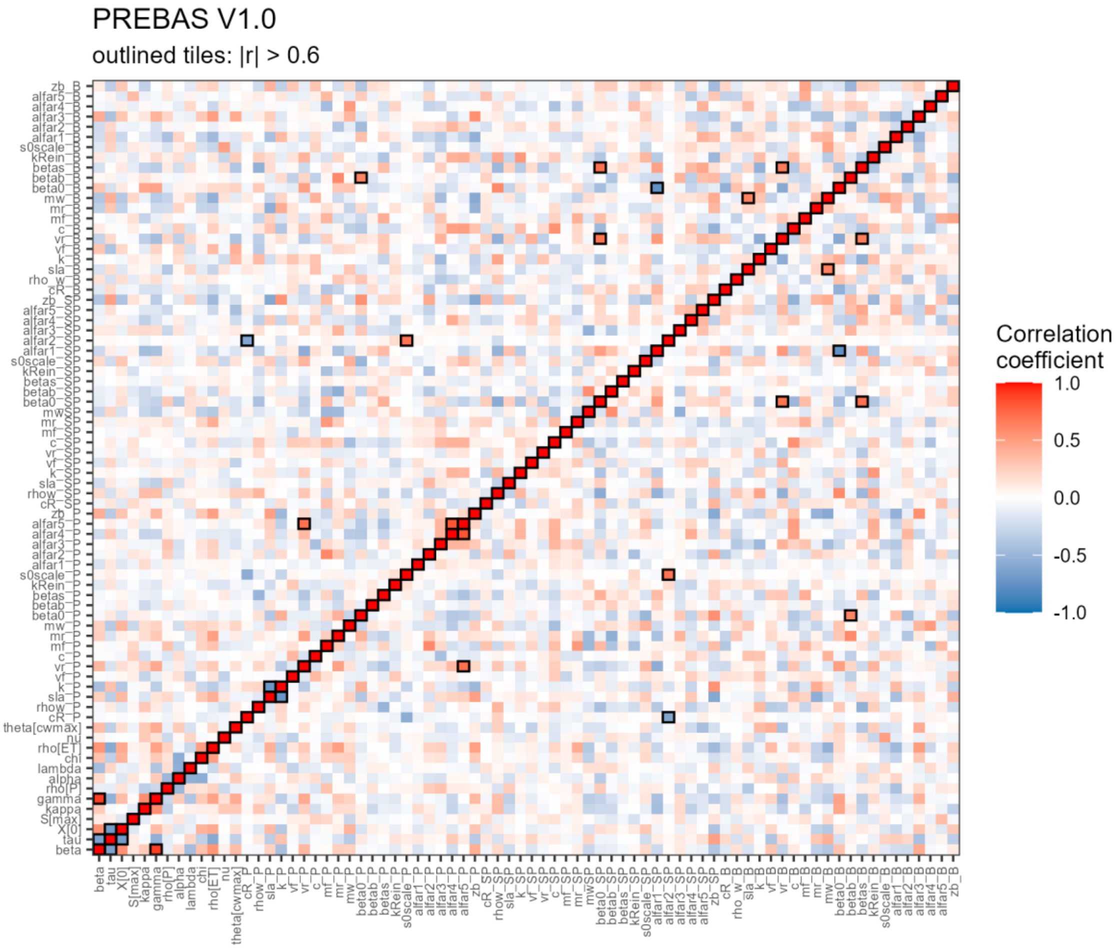


**Figure S2.1** Parameter correlation matrix for PREBAS V1.0.

In PREBAS V1.0, the strongest positive correlation was between the light modifier parameter ($\gamma$) and the temperature response parameter ($\beta$) ($r = 0.90$), indicating that these two parameters compensate for each other in determining canopy light use efficiency. A strong negative correlation was observed between the light extinction coefficient for pine (k_P) and the specific leaf area of pine (sla_P) ($r = -0.71$), reflecting the structural trade-off between canopy light interception and leaf-level properties. Among the PRELES parameters, $\tau$ showed negative correlations with both X[0] ($r = -0.67$) and $\rho ET$ ($r = -0.59$), indicating that the delay parameter for ambient temperature response is not independently constrained from the soil water and acclimation parameters.

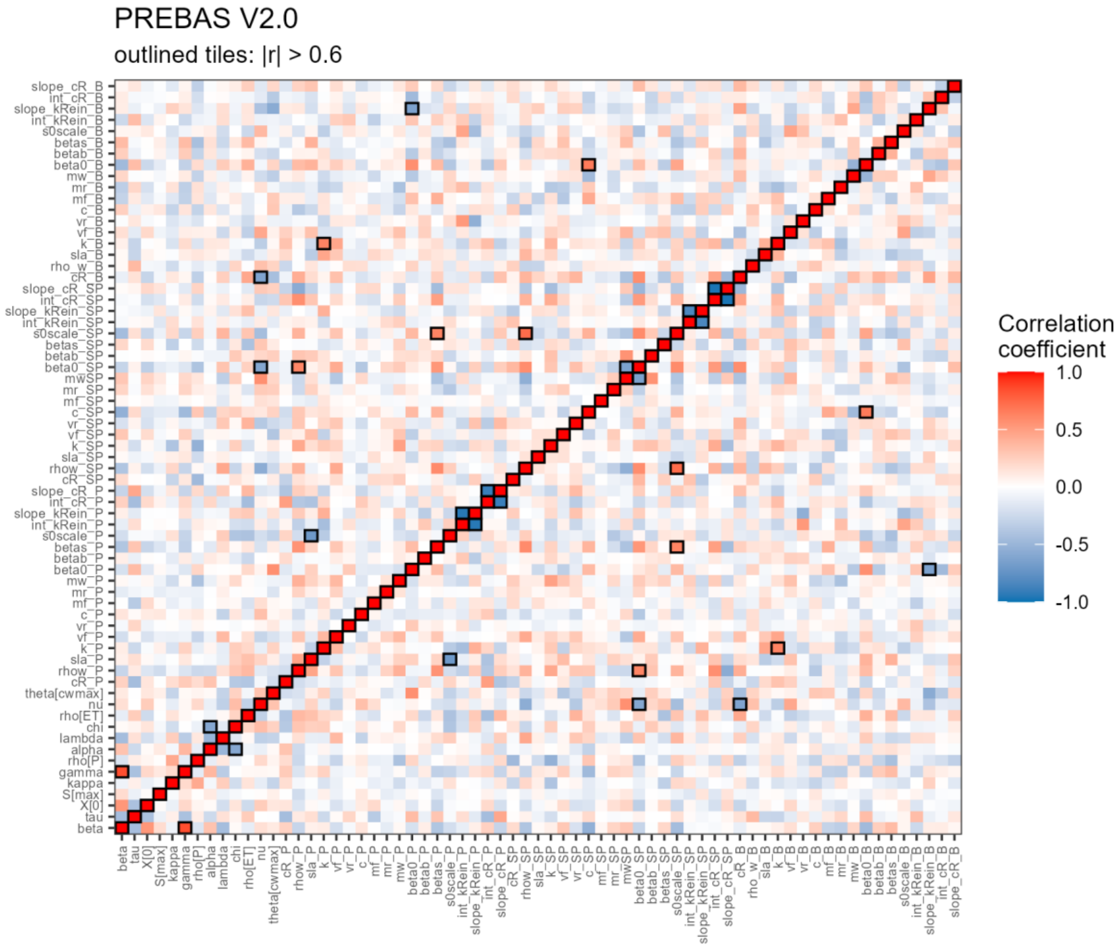



**Figure S2.2** Parameter correlation matrix for PREBAS V2.0.

In PREBAS V2.0, the $\beta$–$\gamma$ correlation was slightly reduced but remained the strongest ($r = 0.85$). In PREBAS V2.0, some new correlations were also observed, like the correlations between wood density of spruce ($\rho W\_SP$) and the photosynthetic scaling parameter (s0scale_SP) ($r = 0.73$), and between s0scale_P and sla_P ($r = -0.71$). These reflect the new parameterisation of spruce foliage and photosynthetic capacity introduced in V2.0, where the s0scale parameter limits photosynthesis in full light and thus compensates for changes in canopy structure parameters. The $\alpha$–$\chi$ correlation (transpiration–evaporation trade-off) strengthened slightly from $r = -0.56$ in V1.0 to $r = -0.60$ in V2.0, indicating that this fundamental water balance constraint was preserved across model versions.

Additional independent data streams might help to better represent these parameters and reduce the correlations between them. In particular, direct measurements of foliage properties, such as species-specific SLA, needle longevity, and canopy light extinction profiles, would help disentangle the k–SLA and s0scale–SLA trade-offs. Similarly, expanding the number of EC sites used in calibration would help improve the parameters like $\beta$ and $\gamma$.

### S3. Transect runs

PREBAS simulations were carried out at 7 transect sites with five site fertility classes using the calibrated parameter sets. The details of the simulation setup can be found in section 3.2.1. Simulated net ecosystem production (Figure S3.1) and stand volumes (Figure S3.2) in even-aged pine and spruce stands distinctly reflected the effects of site type and latitude gradient in PREBAS V2.0.

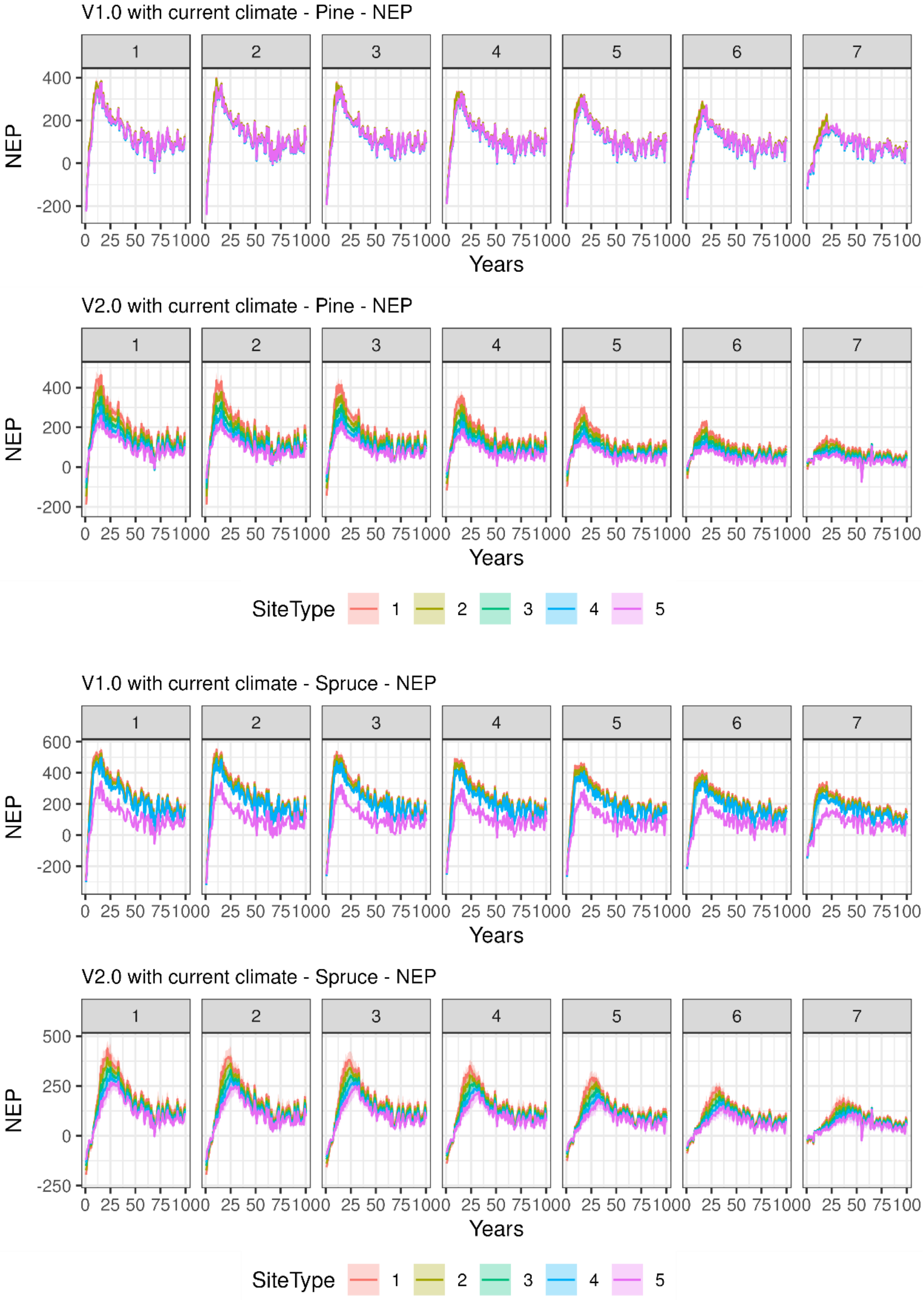


**Figure S3.1** Trends of NEP (gC $m^{-2}$ $y^{-1}$) against age in even-aged Pine and Spruce stands at the 7 sites across the south–north transect with different site types.

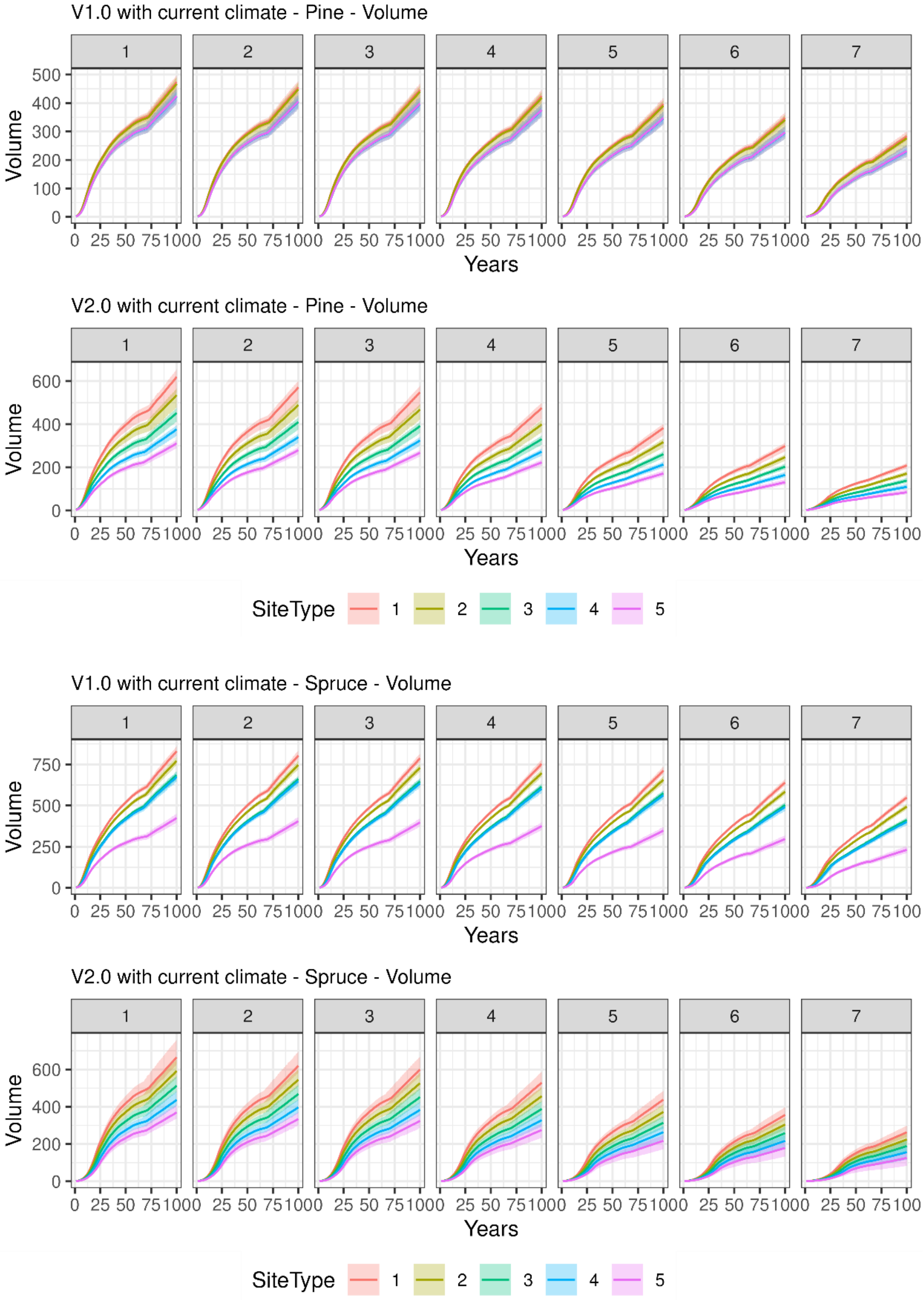


**Figure S3.2** Trends of stand volume ($m^3$ $ha^{-1}$) against age in even-aged Pine and Spruce stands at the 7 sites across the south–north transect with different site types.
